# Cross-platform analysis links protection against Rift Valley fever virus to a multifactorial antibody response trajectory involving class switching and Fc engagement

**DOI:** 10.64898/2026.12.15.768589

**Authors:** Rachael E. Rush, Ashley M. Divens, Sanjyot V. Shenoy, Kaleigh A. Connors, Carlie L. Queen, Augusta M. Vincent, Angel M. Kindsvogel, Alex J. Benton, Brooke A. Snow, Jackson J. McGaughey, Marjorie Cornejo Pontelli, Deborah C. dos Anjos Carvalho, David L. Donermeyer, David A. Price, Farheen Fatma, Giada R. Romano, W. Paul Duprex, Kevin R. McCarthy, Sean P.J. Whelan, Daisy W. Leung, Gaya K. Amarasinghe, Jishnu Das, Anita K. McElroy, Amy L. Hartman

**Author notes:** These authors contributed equally (Ashley M. Divens, Sanjyot V. Shenoy).

## Abstract

Rift Valley fever virus (RVFV) is a mosquito-borne arbovirus with expanding geographic range. No human vaccine is yet licensed, and current veterinary vaccines have important safety and efficacy limitations. Additionally, few head-to-head comparisons of leading vaccine platforms have been reported, limiting qualitative assessment of various vaccine platforms. To address this, we provide side by side comparisons of novel nucleic acid lipid nanoparticle (LNP), protein subunit, and VSV-vectored vaccines, benchmarking each against the live attenuated RVFV-ΔNSsΔNSm strain. Using a lethal murine challenge model, we tested multiple antigen designs, profiled the immune response in depth, and applied machine learning pipelines to uncover integrated immune correlates of protection. Nucleic acid LNPs encoding the full Gn/Gc glycoproteins and a VSV-chimeric vaccine emerged as superior vaccine platforms. Both vaccines fully protected mice and produced class-switched IgG with broad Fc gamma receptor engagement. Truncated and single-glycoprotein constructs, along with protein subunit vaccines, failed to generate this optimal immune profile. Using machine learning analyses, protection from lethal RVFV challenge was associated with a multivariate immune signature rather than a single immune parameter: early priming of the antibody response, and class-switched IgG with broad FcγR binding, directed at an antigen that includes the receptor-binding portion of Gn, were consistently observed for high-performing vaccines. These findings help to explain why neutralization titers alone failed to predict outcome. Using RVFV as a prototype, our findings may help inform the selection of platforms and antigens for testing vaccines against other emerging bunyaviruses.

## INTRODUCTION

Rift Valley Fever virus (RVFV) has the capacity to cause life-threatening hemorrhagic fever and encephalitis in humans along with epizootic potential in livestock [1–8]. It is accordingly recognized as a priority pathogen by the World Health Organization (WHO) and the Coalition for Epidemic Preparedness Innovations (CEPI) warranting vaccine and therapeutic development [9, 10]. Competent mosquito vectors are distributed globally [11, 12], further highlighting the risk of RVFV emerging in new areas. A 2025 RVFV outbreak in Mauritania and Senegal led to livestock disease and at least 589 confirmed human cases, including 45 deaths [13]. The RVFV prevalence is likely much higher than tallied reports, due to limited diagnostic infrastructure, clinical overlap with similar illnesses, and occurrence of subclinical cases.

Several live attenuated RVFV vaccines (LAV) are used in veterinary applications, but safety concerns including residual virulence, teratogenicity, and reassortment risk limit their deployment [14–17]. In addition, two human vaccine candidates have been tested in clinical trials, including the four-segmented hRVFV-4s [18], the non-replicating chimpanzee adenovirus vectored vaccine, ChAdOx1 RVF [19], and more recently, the virulence factor-deleted DDvax**™** has advanced towards phase I clinical trials [20, 21]. These vaccines are efficacious in pre-clinical animal studies and immunogenic in Phase I clinical trials yet may not meet accelerated manufacturing requirements needed to respond to newly emerging viral threats.

Despite the breadth of RVFV vaccine literature, correlates of vaccine-conferred protection against RVFV remain incompletely understood. An opportunity remains to directly compare how different vaccine platforms and antigens perform against one another under standardized challenge conditions. Not all experimental RVFV vaccine studies have assessed efficacy in a stringent, lethal model using wild-type RVFV. In addition, most published RVFV vaccine studies have focused on a single platform, which limits direct comparison of protection and immunogenicity across platforms. Additionally, while VSV-chimeric vaccines have been developed for other bunyaviruses [22, 23], efficacy of a VSV-vectored RVFV vaccine in a lethal challenge model remains to be evaluated. In this study, three vaccine platforms (nucleic acid lipid nanoparticle (LNP), adjuvanted protein subunit, and VSV-RVFV-Gn/Gc) were designed and directly compared for efficacy in a lethal wildtype RVFV challenge model. We benchmarked this panel of vaccines against RVFV-ΔNSsΔNSm (ΔNSsΔNSm), a research-grade genetic equivalent of the LAV DDvax**™** [21, 24]. This approach allows direct comparison of the vaccine candidates developed here to a candidate that is currently advancing towards phase I clinical trials [20].

Beyond comparing efficacy, defining correlates of protection is needed to guide the prioritization of vaccine platforms for optimization for future use. Neutralizing antibody responses are widely regarded as the principal correlate of protection against RVFV, supported by passive transfer and vaccination studies [25–29], although cellular immunity may contribute [30, 31]. However, antibody function extends beyond neutralization mediated by the antigen binding region. IgG subclass determines binding of the Fc region to activating and inhibitory Fcγ receptors (FcγRs) and to complement, and therefore influences the effector functions that an antibody can engage [32]. Recently developed multiplexed Fc array assays allow RVFV-specific IgG subclass, FcγR, and complement binding to be profiled [33]. In addition, computational modeling, such as Significant Latent Factor Interaction Discovery and Exploration across biological domains (SLIDE) [34], allows multiparameter analysis of biological inference and interpretation of complex multi-omic data sets. SLIDE has previously been used to identify multivariate signatures underlying disease severity in systemic sclerosis and localized scleroderma [34, 35], epithelial transcriptional rewiring in COPD [36], antibody signatures distinguishing stages of schistosome infection [37], spatial IL-2 micro-niches driving Th2 differentiation in allergic asthma [38], and exercise-induced microbial metabolites in melanoma immunotherapy [39]. In these studies, SLIDE discovered interacting latent factors that were missed by single-parameter analyses.

Across ten RVFV vaccine constructs and three platforms, we measured survival and comprehensive humoral immune profiling aided by SLIDE to identify platform-specific responses, correlates of protection, and humoral immune features that distinguish high– and low-performing vaccines. The nucleic acid-LNP encoding the full length Gn/Gc glycoproteins and the VSV-chimeric platform provided optimal protection from lethal challenge, matching the benchmark LAV ΔNSsΔNSm, whereas protein subunit and truncated LNP constructs provided suboptimal protection. Platform and antigen design shaped distinct humoral and cellular responses, and no single univariate measurement, including neutralization titer, aligned with protection. Multivariable analyses of the humoral response parameters found that survival and high performing vaccines were associated with early priming of neutralizing antibody responses followed by a boost-associated expansion of class-switched IgG and broad FcγR binding. These results inform the rational antigen design and platform selection of next-generation RVFV vaccines and provide a framework that may be rapidly adapted to emerging related viruses.

## RESULTS

### RVFV vaccine design and experimental rationale

The medium (M) segment of RVFV and other phleboviruses is translated into a polyprotein and simultaneously cleaved into a non-structural protein (NSm) and two surface glycoproteins, Gn and Gc (Supplemental Figure 1A). Both Gn and Gc contain transmembrane and cytoplasmic domains; after cleavage, they remain covalently associated as a membrane-bound heterodimer. Gn/Gc heterodimers further form hexamers and pentamers on the virion surface to create a particle with icosahedral symmetry. While the head domain of Gn (the first 316 amino acids; also referred to as the ectodomain) is responsible for receptor binding [40, 41], six other combinations of Gn +/− Gc, with or without their associated transmembrane domains, were evaluated as possible vaccine immunogens (Supplemental Figure 1B). Each of these six constructs was produced as mRNAs with N1-methylpseudouridine (m¹Ψ) modification and encapsulated in SM-102 LNPs.

In addition, we designed a fusion protein containing the ectodomains of Gn (316 aa) and Gc (424 aa) connected by a flexible linker of 15 or 44 amino acids (Supplemental Figure 1C). These antigens, termed Gn15Gc or Gn44Gc, were produced as both recombinant proteins in mammalian cells and expressed by mRNA and encapsulated in LNPs (Gn44Gc only; Supplemental Figure 1B). This fusion protein design allows the glycoprotein ectodomains to remain within proximity to one another to promote broader relevant epitope availability. A VSV chimeric vaccine was also generated containing the RVFV glycoproteins (full-length M segment ORF Gn and Gc with NSm) on a VSV backbone in place of the VSV-G protein (Supplemental Figure 1D). We benchmarked these vaccine platforms against an attenuated vaccine strain of RVFV, ΔNSsΔNsm, which lacks both nonstructural proteins NSs and NSm (Supplemental Figure 1D) [20]. These ten different vaccine formulations encompassing three different vaccine platforms (nucleic acid-LNP, protein, and live) were evaluated for efficacy by lethal challenge with wildtype RVFV strain ZH501.

We chose a prime-boost approach using a high dose of each vaccine (5 µg for nucleic acid-LNP vaccines, 50 µg for protein vaccines (adjuvanted 1:1 with Addavax), 1×10^6^ FFU of VSV-RVFV, and 1×10^5^ FFU of ΔNSsΔNSm). Male and female wildtype C57BL/6 mice were vaccinated via an intramuscular (IM) injection, boosted three weeks later in the same leg, and challenged three weeks after boost with 20 plaque forming units (PFU) of RVFV ZH501 in the contralateral footpad (20x the LD_100_ [42]) (Supplemental Figure 2). Mice were bled at baseline (pre-vaccination), prior to boost (pre-boost, day 21 or D21), and prior to challenge (pre-challenge, day 42 or D42) to obtain longitudinal measurements across constructs and platforms. Additionally, a separate set of mice were vaccinated in the same manner, and splenocytes were isolated on D42 for the characterization of virus-specific T cell responses.

### RVFV vaccines provide a range of protection against lethal RVFV challenge

The primary readout for the vaccine efficacy study was survival. Mice did not demonstrate any signs of distress or weight loss following vaccination or boost, indicating lack of significant toxicity from the designed vaccines. Among the nucleic acid-LNP vaccines, constructs containing Gn (GnGc-full-length (FL), Gn44Gc, and Gn-FL) conferred the most protection from lethality (100%, 94%, and 94% survival, respectively) (Figure 1A). While the construct encoding the entire Gn region (Gn-FL) protected 94% of the mice, the head/ectodomain alone (Gn-e) conferred intermediate protection (75% survival), indicating that inclusion of Gn Domain C and the transmembrane/cytoplasmic portions of the protein perhaps conveys more stable antigen expression and presentation. Constructs containing permutations of Gc alone (Gc-FL and Gc-e) provided suboptimal protection (44% and 25% of animals, respectively) (Figure 1A), supporting that the incorporation of Gn into a vaccine platform is important for vaccine-mediated protection [43]. Based on this panel of constructs, nucleic acid-LNP vaccines conferred variable protection from lethal challenge, with inclusion of Gn conferring the greatest protection.

**Figure 1:**
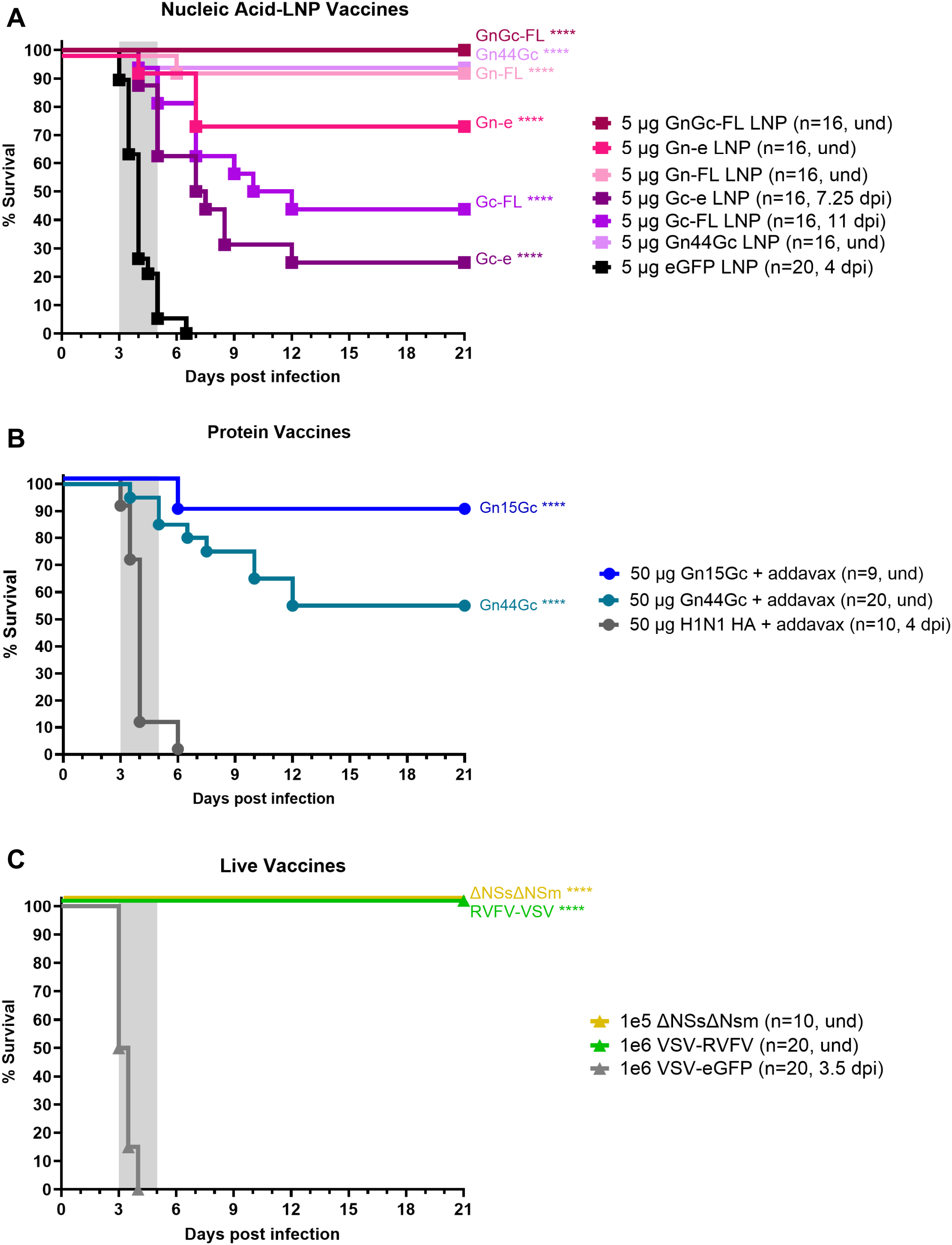
RVFV vaccines protect against lethal challenge. Survival outcomes of A) nucleic acid-LNP, B) protein subunit, and C) ΔNSsΔNSm and VSV-RVFV vaccinated mice compared to controls. Number of mice per group and median survival are reported in the legend. Und=undetermined. Mantel-Cox test was used to assess significant differences between vaccinated groups compared to each control vaccine per platform. Each vaccine construct was evaluated in at least two separate experimental replicates. ****P < 0.0001.

Both protein-based vaccines contained the Gn and Gc ectodomains connected by a flexible linker of either 15 or 44 amino acids. The protein preparations were adjuvanted 1:1 with Addavax and administered at a dose of 50 µg per animal following the same experimental outline (Supplemental Figure 2). The Gn15Gc vaccine conferred 89% protection whereas the Gn44Gc construct protected 55% of mice (Figure 1B), which is less than the 94% protection seen when Gn44Gc is encoded by nucleic acid-LNP (Figure 1A). Compared to both nucleic acid-LNP and adjuvanted subunit platforms, the live vaccine platforms provided superior protection among all groups tested. Both the LAV ΔNSsΔNsm and the chimeric VSV-RVFV vaccine protected 100% of immunized and challenged mice (Figure 1C). Across all vaccine platforms, mice that received the control constructs (mRNA-eGFP-LNP, H1N1 HA protein + Addavax, or VSV-G/eGFP, respectively) succumbed to disease 3 – 5 days post infection (dpi). No sex-related differences were observed in any of the vaccine platforms.

### RVFV vaccines elicit humoral immune responses

RVFV antigen-binding and neutralization titers were measured in immunized mice at the pre-boost (after dose 1; D21) and pre-challenge (after dose 2; D42) time points. Using an ELISA, all of the vaccine platforms elicited detectable binding IgG titers after a single dose (pre-boost) (Figure 2A, left panel). Among the nucleic acid-LNP platforms, GnGc-FL and Gn-e induced the highest pre-boost binding titers (average Log_2_ endpoint titer ∼15 and 16) which is on par with the two live vaccines. Boosting increased the Gn/Gc specific antibody titers across all groups, with pre-challenge endpoint titers generally 3-4 log_2_ higher than pre-boost levels (Figure 2A, right panel). Notably, Gc-e and Gc-FL, the two least protective constructs, induced the lowest IgG binding titers after both 1 or 2 doses. The Gc-FL LNP group showed the greatest boost-associated increase in titer and the widest range of responses. The live vaccine platforms (VSV-RVFV and ΔNSsΔNsm) elicited robust and consistent binding after a single dose. Of note, after the second vaccine dose, the two protein adjuvanted vaccines induced similar levels of binding titers as the live viruses despite providing suboptimal protection, suggesting that pre-challenge binding titers are not necessarily strong indicators of protection.

**Figure 2:**
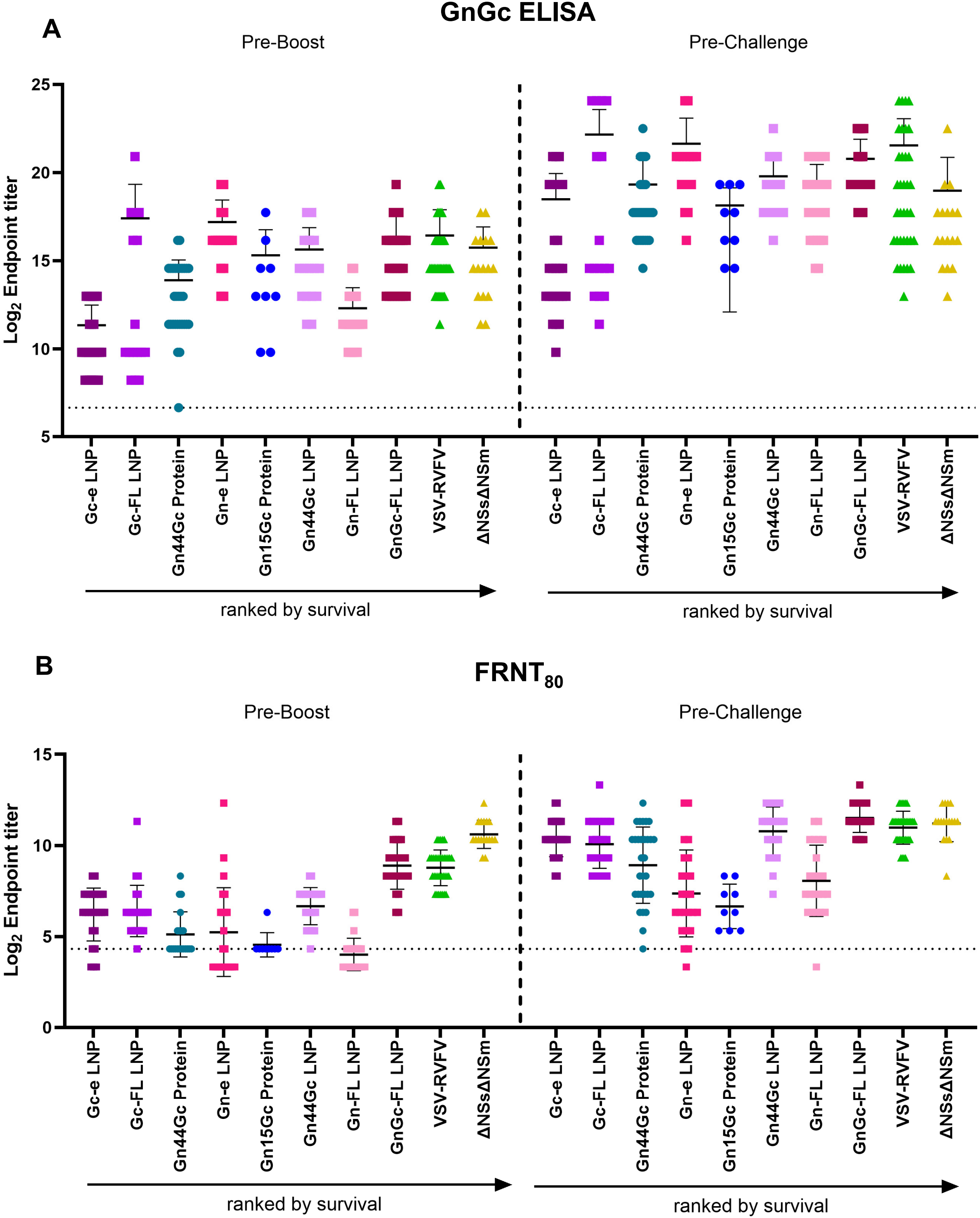
RVFV vaccines elicit antigen specific and neutralizing antibodies. A) ELISA binding titers against RVFV Gn/Gc using Gn44Gc as the coating antigen, and B) focus reduction neutralization titers (FRNT_80_) against live RVFV. Log_2_ endpoint titers were graphed for each platform, and vaccines were plotted on the x-axis ranked by survival outcome. Spearman correlation identified no significant association between ELISA or FRNT titers and survival. Dotted line indicates the assay limit of detection. Negative values were set to 10 for FRNT_80_. Graphs depict geometric mean.

Virus neutralization titers were also measured across all platforms using a live RVFV focus-reduction neutralization titer (FRNT) assay (Figure 2B). After the first dose, the GnGc-FL LNP elicited the highest neutralizing titers among the nucleic acid-LNP constructs, while the Gn-e, Gn-FL, and protein subunit vaccines elicited neutralizing titers close to the lower limit of detection of the assay in many of the animals. The live vaccine platforms (VSV-RVFV and ΔNSsΔNsm) also elicited high neutralizing responses after a single dose, with ΔNSsΔNsm inducing the highest titer at D21.

At D42 following the second dose, FRNT_80_ titers increased across most groups. The GnGc-FL LNP maintained high and consistent neutralizing titers, greater than the Gn-e and Gn-FL LNP groups. The Gn44Gc protein vaccine showed a marked increase in FRNT_80_ titers following boost, which was higher than the Gn15Gc protein vaccine, which did not elicit strong FRNT_80_ titers despite boost. The live vaccine platforms continued to elicit uniformly high neutralizing antibody titers at the pre-challenge timepoint.

Neutralization titers at time of challenge did not align directly with survival (Figure 2B). For instance, vaccination with Gn-e and Gn-FL resulted in high survival (75% and 83%, respectively) while inducing the lowest neutralization titers (average Log_2_ titer of 6.9 and 6.6, respectively). Conversely, Gc-based vaccines Gc-e and Gc-FL had lower survival (12% and 38%, respectively) despite moderate FRNT titers (9.8 and 9.9, respectively). For the protein platforms, Gn15Gc induced a greater % survival but lower Log_2_ neutralizing titer compared to Gn44Gc.

For both binding and neutralizing titers, Spearman’s test indicated that there was no significant association between titers and % survival of each vaccine group, although there was a trend towards significance in both parameters on D21 after a single dose of vaccine (Figure 2, left side of graphs) whereas this evened out after the second dose (Figure 2, right side of graphs). Thus, neither binding nor neutralization titers can explain the differences in survival across vaccine groups.

### Vaccine platforms elicit distinct IgG subclass and Fc receptor binding profiles

IgG subclass distribution results from class-switching and influences antibody effector function, since subclasses differ in their abilities to bind to Fc receptors to initiate downstream effector functions and complement activation [32]. To measure the IgG isotype profile elicited by each vaccine platform, the total IgG response was deconvoluted into murine IgG subclasses (IgG3, IgG1, IgG2b, IgG2c) using a newly described multiplexed Fc array assay [33] (Figure 3 and Supplemental Figure 3). In this assay, the mean fluorescence intensity (MFI) reflects the magnitude of binding of serum to each IgG subclass. By plotting the MFI values for each vaccine construct, the two live vaccines induce notably lower levels of binding to IgG1 and higher levels of IgG2c binding (Supplemental Figure 3C and 3E). Conversely, some of the lower performing vaccines induced more robust IgG1 and relatively lower levels of IgG2c binding.

**Figure 3:**
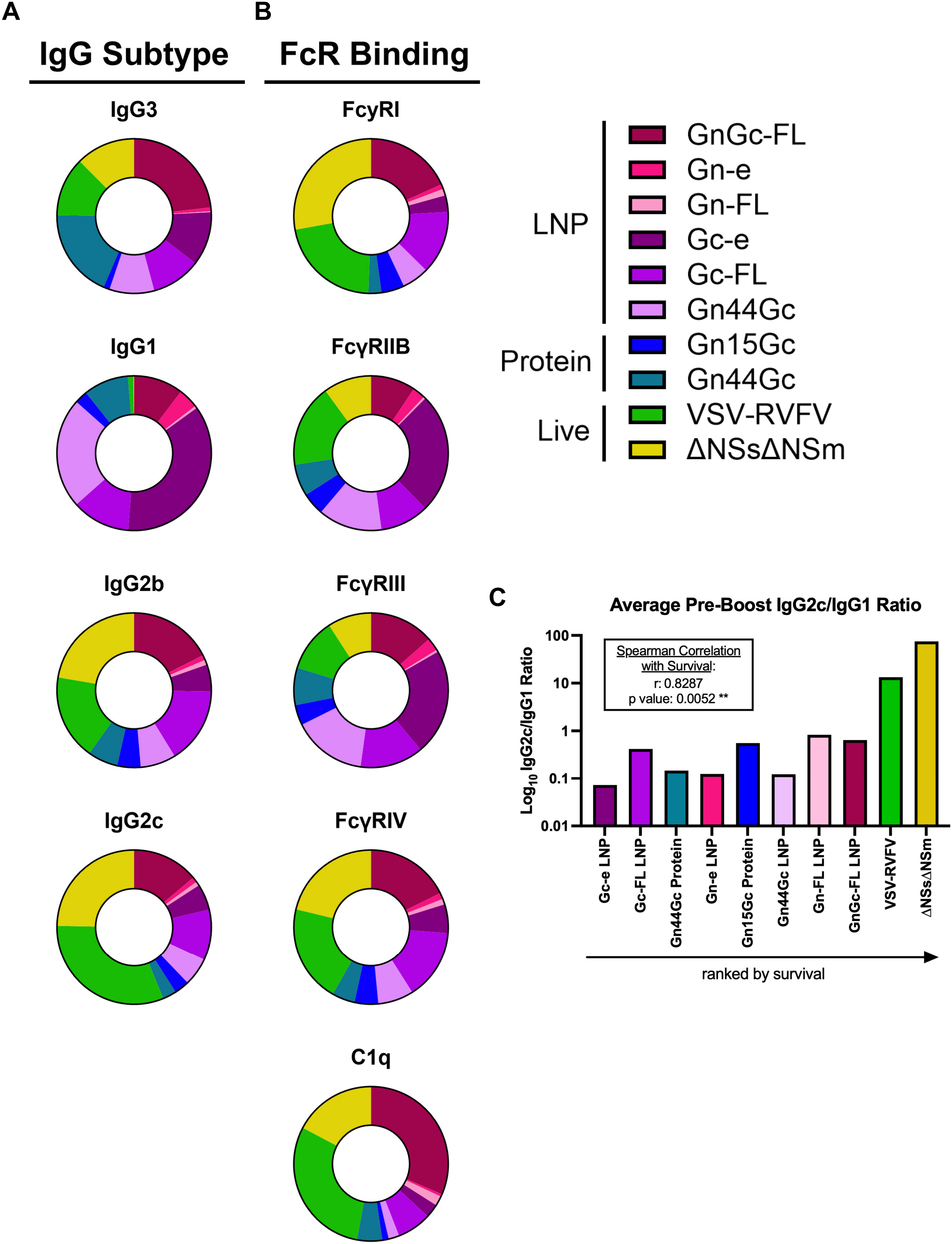
RVFV vaccines induce antigen-specific IgG subclasses and Fc receptor/complement binding. A) Plots depicting the proportion of total antigen-specific IgG subclass signal (IgG3, IgG1, IgG2b, IgG2c) contributed by each vaccine construct at D21. For each subclass, the mean fluorescence intensity (MFI) values were added across all vaccine constructs, and each colored segment represents the percentage of that total attributable to a given construct. B) Plots depicting the proportion of total binding signal to each murine FcγR (FcγRI, FcγRIIB, FcγRIII, FcγRIV) and to complement component C1q contributed by each vaccine construct at D21, calculated and displayed as in (A). C) Log_10_-transformed average MFI of the IgG2c/IgG1 ratio for each vaccine construct at the pre-boost timepoint ranked by survival following challenge. Spearman correlation identified a strong positive correlation between IgG2c/IgG1 ratio with survival (r = 0.8287, p = 0.0052).

To aid in visualization of these data, we used radar plots to display the relative proportion of each IgG subclass induced by vaccination (D21) with each individual vaccine construct (Figure 3A). For each subclass, the MFI values were added cumulatively, and the radar plot indicates the proportion of the total binding attributable to each vaccine. Based on this analysis, the two live vaccines elicited a high proportion of IgG2b and IgG2c, indicating a skew towards a Th1 response; conversely, very little IgG1 was induced by either of the live vaccines. Among all other vaccines tested, the GnGc-FL nucleic acid-LNP, which induced 100% protection from challenge, elicited a higher proportion of IgG3, IgG2b and IgG2c than the others, including the Gn44Gc LNP, which induced primarily IgG1.

The IgG2c/IgG1 ratio is an indicator of Th1 versus Th2 polarization in C57BL/6 mice since cytokine responses drive IgG subtype class switching [32]. A higher ratio indicates a more Th1-skewed, IgG2c-dominant antibody response, while a lower ratio indicates a more Th2-skewed, IgG1-dominant response. Viral infection in C57BL/6 mice usually drives a Th1-skewed response and class switching to IgG2c [44, 45]. Both live vaccines, as well as the highly protective GnGc-FL and Gn-FL nucleic acid-LNPs, induced the highest IgG2c/IgG1 ratios suggesting stronger initiation of a Th1-driven response. Spearman’s correlation analysis indicated a significant correlation between IgG2c/IgG1 ratio and survival (Figure 3C). However, the Gc-FL LNP and Gn15Gc protein vaccines elicited an IgG2c/IgG1 ratio comparable to the GnGc-FL and Gn-FL LNPs despite providing suboptimal protection, suggesting that other correlates may drive protection in a multivariable manner. Thus, IgG subclass distribution was associated with but did not completely predict protection, indicating that isotype distribution needs to be evaluated in combination with other measurements.

Antibody quality depends not only on antigen binding or neutralization, but also on the ability of antibodies to engage Fc receptors (FcRs) and the complement component C1q, which in turn drives downstream Fc effector responses [46, 47]. Binding to FcγRI, FcγRIV and FcγRIII typically promotes activation of Fc effector responses such as antibody-dependent cell killing, whereas binding to the inhibitory receptor FcγRIIB typically dampens these responses [32]. We measured FcγR subtype binding using a recently developed in-house multiplexed murine Fc array assay [33]. The two live vaccines, VSV-RVFV and ΔNSsΔNSm, alongside the GnGc-FL and Gc-FL LNP immunogens, generally induced antigen-specific antibodies that exhibited a higher magnitude of binding to the activating receptors FcγRI and FcγRIV and C1q compared to the other vaccines pre-boost (Figure 3B and Supplemental Figure 4), indicating broad Fc-mediated effector potential, consistent with the observed class switching.

### Vaccines elicit unique multivariable humoral immune signatures that are specific to the platform and vaccine composition

Vaccine-mediated protection is rarely attributable to a single immune parameter. Univariate comparisons of classical binding and neutralizing titers, as well as IgG subclasses and Fc receptor binding highlighted differences in responses to the vaccines used here but they did not reveal which features, alone or in combination, best distinguish protected from non-protected animals. Longitudinal measurements from individual animals along with matched clinical outcome information provide a powerful data set for computational analyses. The humoral data was analyzed using Significant Latent Factor Interaction Discovery and Exploration (SLIDE), an interpretable machine learning approach [34]. SLIDE models identify explanatory “latent factors (LF)” (defined as context-specific groups of –omic features, in this case humoral features) underlying outcomes (i.e. protection from lethal challenge). SLIDE has been used to successfully discover novel mechanisms in a range of infectious and autoimmune disease contexts [34–39].

We built three different SLIDE models to identify: 1) which humoral immune features explain platform-specific differences in response (“platform” model), 2) humoral signatures associated with protection i.e. survival (“protection” model), 3) humoral features discriminating high performing vs low performing vaccines (“performance” model). Humoral measurements after a single dose (D21) and two doses (D42), as well as the corresponding log-transformed fold-change of each measurement from D42 to D21 (FC_42/21_) were used as input for the SLIDE models. The FC_42/21_ measurement is an indicator of the change in each parameter between D21 and D42 and is thus indicative of boost-associated changes.

To determine platform-specific differences in humoral responses, we chose one vaccine per platform (Gn44Gc nucleic acid LNP, Gn44Gc protein, VSV-RVFV, and ΔNSsΔNSm). Pairwise comparisons were made (each specific vaccine platform versus the rest). Model performance and significance was assessed using rigorous permutation testing, yielding significance across all pairwise comparisons (Figures 4A). Discrimination was high for all four platforms and significantly exceeded that of permuted models (negative controls).

**Figure 4:**
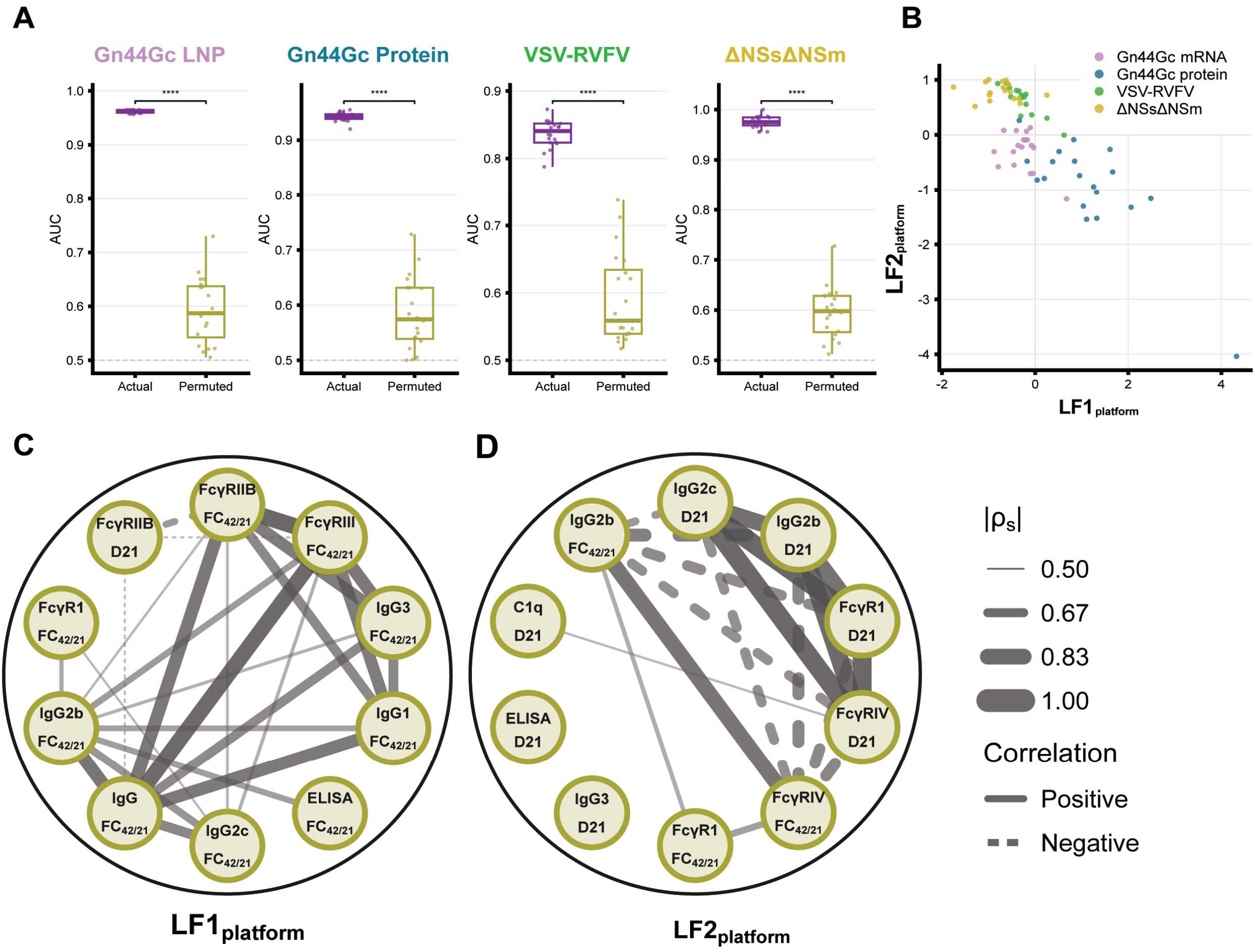
Platform-specific humoral immune signatures based on SLIDE computational analysis. Four vaccines that all encode Gn and Gc were compared: Gn44Gc LNP (n = 18), Gn44Gc protein (n = 19), VSV-RVFV (n = 15) and ΔNSsΔNSm (n = 17), using 26 humoral measurements per mouse (13 assay readouts, each as a D21 level and as FC_42/21_; n = 69 mice in total). One SLIDE model was trained per vaccine, with mice that received that vaccine labelled 1 and mice that received any of the other three labelled 0. The four models were fitted with a common set of hyperparameters and therefore share an identical latent space; they differ only in which latent factors are significant for their own outcome. A) Ten-fold cross-validated AUROC (20 replicates) of the SLIDE model for Gn44Gc LNP (median 0.96), Gn44Gc protein (0.94), VSV-RVFV (0.84) and ΔNSsΔNSm (0.98), compared with a permuted-label control (medians 0.56–0.60). Brackets are Mann–Whitney U tests; ****P < 0.0001. B) Latent space of the two standalone significant latent factors shared by all four models (LF1_platform_, x axis; LF2_platform_, y axis). Each dot is one mouse, colored by vaccine) Correlation networks of C) LF1_platform_ and D) LF2_platform_. Nodes are the humoral measurements assigned to the factor in all four models. Edges are Spearman correlations across the 69 mice; only pairs with |ρ_s_| ≥ 0.5 and a Benjamini–Hochberg-adjusted permutation FDR < 0.05 are drawn. Edge thickness scales with |ρ_s_|; solid lines indicate positive and dashed lines negative correlations.

Using this platform model, vaccine platform-specific responses were driven by two significant groups of factors, termed latent factors (LF) LF1_platform_ and LF2_platform_, with results clustering in a platform-specific way: the two live vaccines clustered together, the nucleic acid LNP was intermediate, and the protein platform more distal (Figure 4B). The latent factors show separation of the platforms with decent effect sizes for all four SLIDE models, further strengthening their selection (Supplemental Figure 5). Correlation networks (Figures 4C,D) revealed that the LF1_platform_ was driven by boost-associated changes (FC_42/21_) in FcγRI, FcγRIIB and FcγRIII binding, together with FC_42/21_ of total IgG, IgG1, IgG2b, IgG2c, and IgG3 subclasses (Figure 4C). Most features within LF1_platform_ were positively correlated with each other; however, early (D21) binding to FcγRIIB was negatively associated with total IgG and FC_42/21_ in binding to FcγRIIB and FcγRIII, suggesting that early binding to the inhibitory receptor FcγRIIB may dampen the overall response by time of challenge.

In comparison, LF2_platform_ was composed mainly of D21 measurements (Figure 4D), suggesting that early responses (pre-boost) drove differences in platform-initiated outcomes. Specifically, D21 IgG2b, IgG2c, FcγRI, and FcγRIV binding responses, which were strongly positively intercorrelated, drove these differences. LF2_platform_ also included C1q, total IgG binding via ELISA, and IgG3 at D21, plus FcγRIV and IgG2b FC_42/21_.

Together, these data indicate that the vaccine platforms elicit distinct, quantitatively separable humoral immune profiles driven by IgG class switching and binding to activating FcγR (LF1_platform_) and early D21 responses (LF2_platform_).

### Neutralization priming and boost-associated Fc expansion are associated with survival

To define humoral responses driving correlates of protection from RVFV challenge, animals with a complete set of measurements in the survival studies were included in the protection model SLIDE analysis. An initial unsupervised visualization showed clear differences in humoral profiles by vaccine platform and antigen (Figure 5A). Animals receiving live vaccines formed a distinct cluster, with the high performing Gn/Gc FL nucleic acid LNP close by. Animals clustered with others receiving the same vaccine (Figure 5A). Given these differences and those elucidated in the prior analyses, we sought to evaluate whether there are any common correlates of protection from challenge that are independent of differences in vaccine arms.

**Figure 5:**
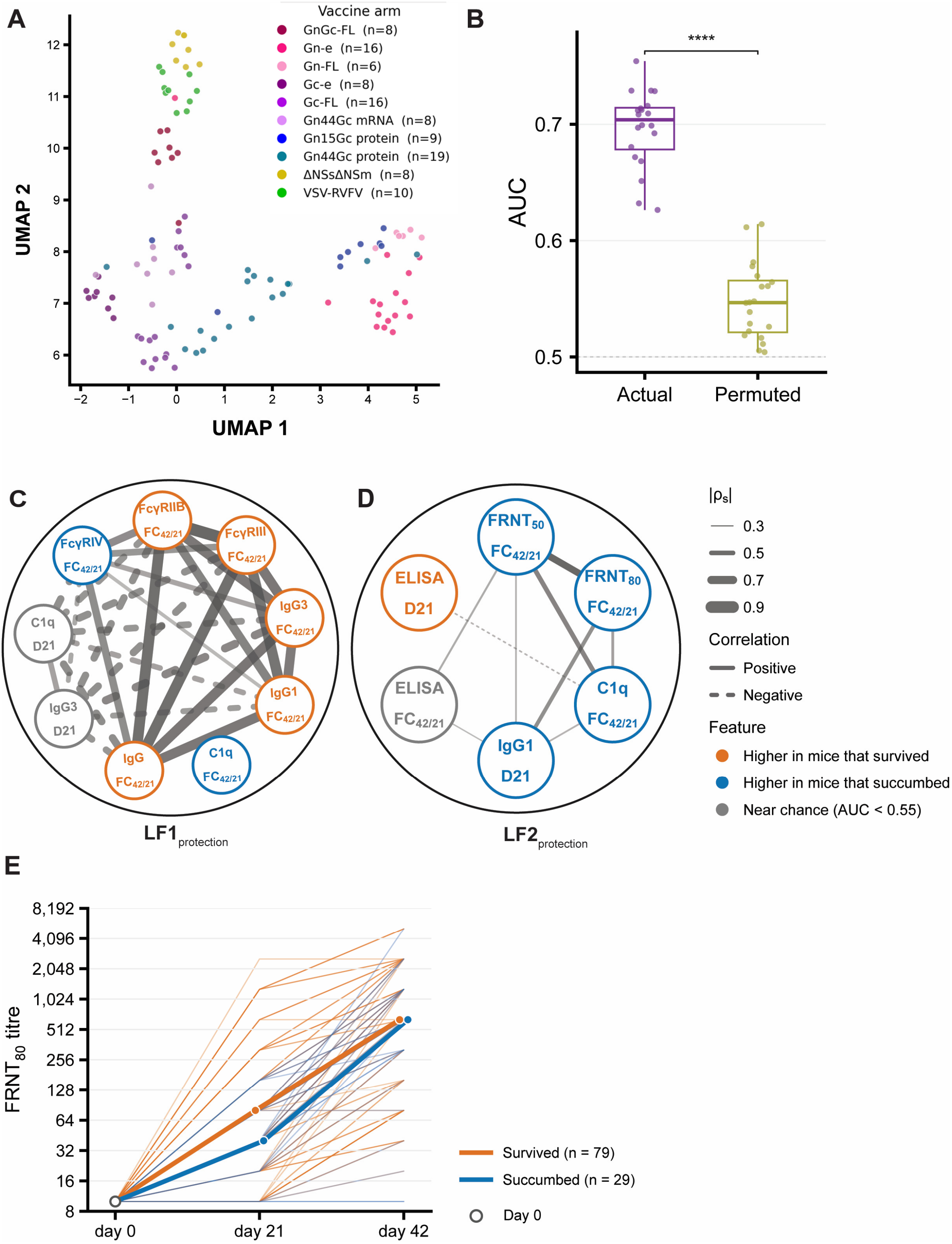
Correlates of protection SLIDE model. All panels use the n = 108 challenged mice with complete humoral data (79 survived, 29 succumbed) from ten vaccine constructs. A) UMAP of the 26 standardized humoral measurements; each dot is one mouse, colored by vaccine construct. B) Ten-fold cross-validated AUROC (20 replicates) of the SLIDE model for survival, which included latent-factor interaction terms, compared with a permuted-label control (medians 0.70 and 0.55). The bracket is a Mann–Whitney U test; ****P < 0.0001. Correlation networks of C) LF1_protection_ and D) LF2_protection_. Nodes are the humoral measurements assigned to the factor, with outline color showing the direction of the measurement’s own association with outcome (orange, higher in mice that survived; blue, higher in mice that succumbed; grey, single-measurement AUROC < 0.55). Edges are Spearman correlations across the 108 mice; only pairs with |ρ_s_| ≥ 0.3 and Benjamini–Hochberg-adjusted permutation FDR < 0.05 are drawn. Edge thickness scales with |ρ_s_|; solid lines indicate positive and dashed lines negative correlations. E) FRNT_80_ titer of each mouse at day 0, 21 and 42 on a log_2_ axis (absolute values, untransformed). Day 0 is set to the assay limit of detection (10) for every mouse and is shown as an open marker. Thin lines are individual mice, colored by outcome; thick lines are the group median at each timepoint.

A protection SLIDE model was developed to discriminate animals by survival status independent of vaccine arm; the model provided significant discrimination between mice that survived vs those that did not (Figure 5B). Our SLIDE models remain equally predictive of correlates of protection when we focus on vaccine arms that do not involve a vaccine adjuvant (Supplementary Figure 6B-E). This confirms the robustness of the identified pan-arm correlates across platforms.

The protection SLIDE model identified two significant latent factors, LF1_protection_ and LF2_protection_ that were sufficient to discriminate mice by survival status (Figures 5C,D). Correlation networks reveal that LF1_protection_ comprised boost-associated increases (FC_42/21_) in total IgG, IgG1, IgG3, and FcγRIIB and FcγRIII binding, which were strongly intercorrelated and higher in mice that survived, together with FC_42/21_ in FcγRIV and C1q binding, which were high in mice that succumbed (Figure 5C). Surviving animals generally had higher LF1_protection_ scores, suggesting that when vaccines induced broader FcR binding and IgG class switching pre-challenge versus pre-boost, mice were more likely to be protected (Supplemental Figure 6A).

Conversely, LF2_protection_ was comprised mainly of neutralization titers, C1q, and total IgG binding. LF2_protection_ indicates that mice with a higher FC_42/21_ value in neutralization (FRNT_50_ and FRNT_80_) titers and C1q binding were more likely to succumb, which is somewhat counterintuitive given neutralizing antibodies are associated with protection from RVFV [25, 29–31]. However, these data implied that mice which had a slower initiation of neutralizing antibody titers were less primed at the pre-boost (D21) timepoint, resulting in a higher FC_42/21_ value. To confirm this, we plotted D0, D21, and D42 FRNT_80_ titers by survival outcome (Figure 5E). Mice that succumbed had lower FRNT_80_ titers at D21, whereas titers at D42 were similar between groups, consistent with the high FC_42/21_ in these animals reflecting delayed early priming rather than a greater final response at time of challenge. This change between D21 and D42 is also appreciable in Figure 2B.

Together, these data suggest that survival was associated with the trajectory of the humoral response, namely early priming of neutralizing antibody followed by a boost-associated expansion of class-switched IgG and FcR binding. Furthermore, while neutralizing titers are clearly important, survival was not associated with any single measurement, supporting a multifaceted humoral contribution to protection across vaccines.

### FcγR binding distinguishes high- from low-performing vaccine arms

In parallel to the correlates of protection analyses outlined in Figure 5, which identified latent factors distinguishing animals that survived from those that succumbed, a complementary analysis was performed to determine which features distinguish high-performing (>70% survival) from poorly performing (<40% survival) vaccines. This performance model directly addresses which humoral profiles accompany effective vaccine designs, beyond predicting survival of an individual animal.

The low performing group comprised the two Gc-only LNP constructs (Gc-e and Gc-FL; Figure 1A), so this analysis also contrasts constructs lacking Gn with those that include it. Performance SLIDE analysis provided excellent discrimination between the high-performing and poorly performing vaccine arms (Figure 6A). Three significant latent factors, LF1_performance_, LF2_performance_, and LF3_performance_ were sufficient to distinguish high from low performing arms (Figures 6 C-D and Supplemental Figure 7B), with LF1_performance_ and LF2_performance_ having the highest effect sizes and chosen for representation through a scatter plot (Figure 6B). Unsupervised UMAP plot shows clustering of low-performing arms (Supplemental Figure 7A). LF2_performance_ was composed primarily of boost-associated FC_42/21_ features, including binding to FcγRIIB, FcγRIII, total IgG, IgG1 and IgG3 binding, all of which were strongly correlated with one another and in higher performing arms (Figure 6D). Early IgG ELISA titers (D21) were also strongly associated with high performing arms. In contrast, D21 FcγRI binding, C1q binding, and IgG3 were higher in low-performing arms, which may reflect weaker initiation of class switching in these constructs.

**Figure 6:**
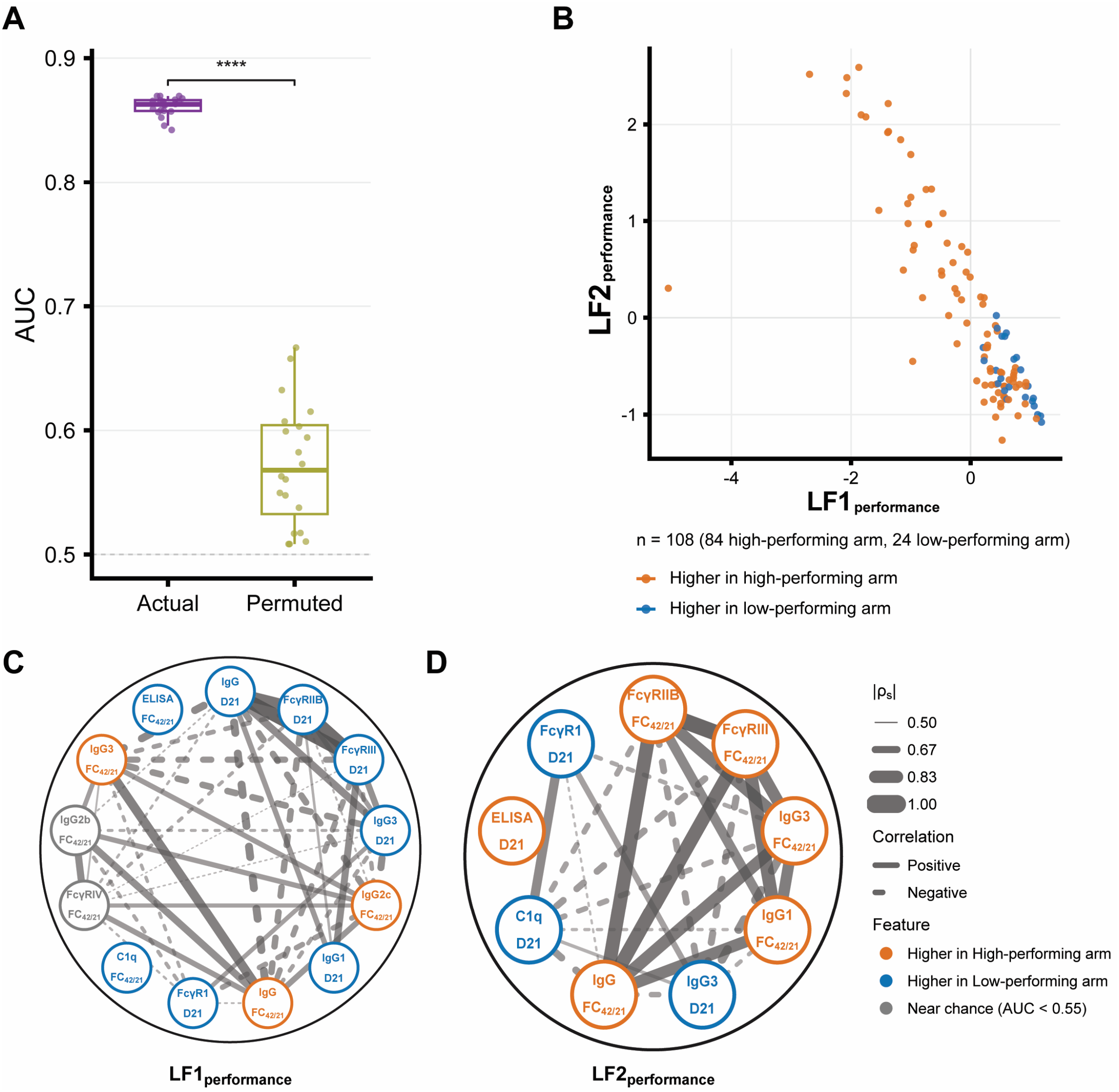
High- versus low-performing vaccine arms SLIDE model. Each vaccine construct was assigned to a performance tier by its survival rate among the n = 108 challenged mice with complete humoral data measurements: high-performing (> 70% survival; ΔNSsΔNSm, VSV-RVFV, GnGc-FL, Gn15Gc, Gn44Gc LNP, Gn-FL, Gn-e and Gn44Gc protein; 84 mice) or low-performing (< 40% survival; Gc-FL, ∼38%, and Gc-e, ∼12%; 24 mice). The tier is a property of the construct, so every mouse that received the same construct carries the same label. A) Ten-fold cross-validated AUROC (20 replicates) of the SLIDE model separating high- from low-performing arms, compared with a permuted-label control (medians 0.86 and 0.57). The bracket is a Mann–Whitney U test; ****P < 0.0001. B) Latent space of the two standalone significant latent factors with the largest Cliff’s δ, LF1_performance_ (x axis) and LF2_performance_ (y axis). Each dot is one mouse, colored by the tier of its arm (orange, high; blue, low). Correlation networks of C) LF1_performance_ and D) LF2_performance_. Nodes are the humoral measurements assigned to the factor, with outline color showing whether the measurement is higher in high-performing arms (orange) or in low-performing arms (blue); grey nodes have a single-measurement AUROC < 0.55. Edges are Spearman correlations across the 108 mice; only pairs with |ρ_s_| ≥ 0.5 and Benjamini–Hochberg-adjusted permutation FDR < 0.05 are drawn. Edge thickness scales with |ρ_s_|; solid lines indicate positive and dashed lines negative correlations. The model identified a third standalone significant latent factor, which is not shown.

LF1_performance_ captured a much more intricate correlation network, including FC_42/21_ of total IgG, IgG3, and IgG2c, which were higher in high-performing arms, and D21 measurements of total IgG, FcγRIIB, FcγRIII, IgG1, and IgG3, which were higher in low-performing arms. Thus, high-performing arms were characterized by greater boost-associated expansion of class-switched IgG and FcγRIIB and FcγRIII binding, a signature that overlaps with the survival-associated features identified at the level of individual animals (Figure 5C), whereas low-performing arms displayed comparatively higher early binding values with smaller gains in IgG subclass and FcγRIIB and FcγRIII binding.

### Choice of platform markedly alters virus-specific T cell profile

The SLIDE models described above included only humoral measurements because T cell data can only be obtained from mice that were euthanized before challenge and therefore have no associated survival outcome. Nonetheless, we characterized the T-cell responses elicited by each vaccine. Virus-specific CD4+ and CD8+ T cell production of the key cytokines IFN-γ, TNF-α, and IL-2 were measured following stimulation with a pool of RVFV Gn/Gc peptides. Both the magnitude and the quality of the antigen specific T cell response differed dramatically based upon the vaccine platform and antigen design. The nucleic acid LNP-based vaccines, especially the GnGc-FL and the Gn-FL immunogens, induced robust production of cytokines from CD4 T cells (Figure 7A) at levels that were 10-fold higher than the cytokine response induced by the protein adjuvanted vaccine. The GnGc-FL nucleic acid-LNP also induced production of IFN-γ and TNF-α but not IL-2 from CD8+ cells, and this was notably the only vaccine tested in this study that induced Gn/Gc specific CD8 T cell responses that were statistically significant above baseline controls. In contrast, the Gn44Gc protein-based vaccines had the lowest magnitude of Gn/Gc-specific T cells across vaccine platforms with only CD4 T cells producing modest levels of IL-2 (Figure 7B). Constructs containing the transmembrane domains, i.e., GnGc-FL and Gn-FL, produced the highest T cell responses, suggesting that the transmembrane domain may be important for cellular responses. Both live viral vaccines induced robust cytokine responses from CD4 T cells (Figure 7C), although to a lower magnitude than was observed with RNA delivery of the same glycoprotein immunogens. Taken together, the nucleic acid-LNP and live virus vaccines were superior at inducing T cell responses, and the responses were polyfunctional and primarily within the CD4+ cell compartment.

**Figure 7:**
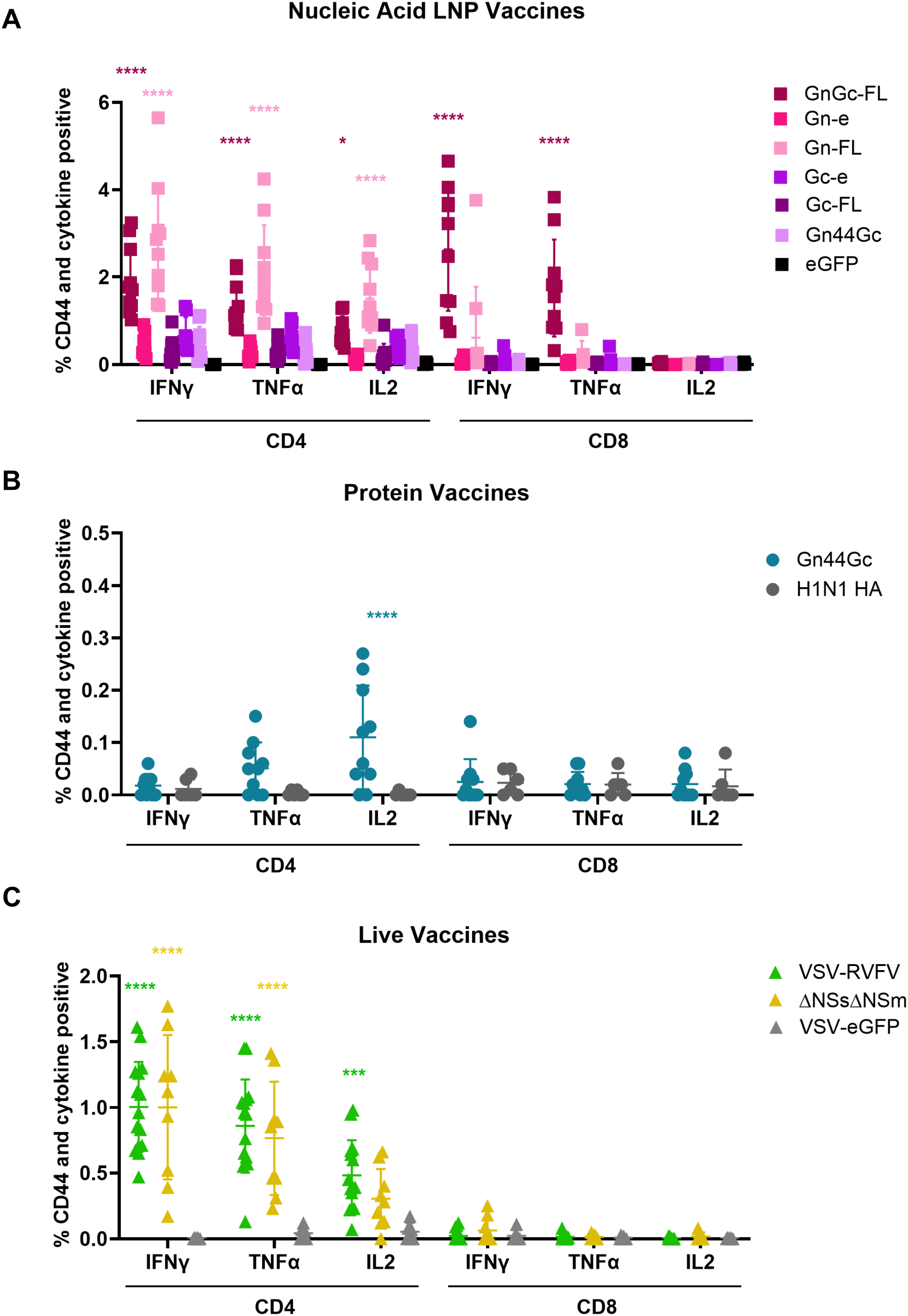
Vaccine-elicited T cell responses differ across vaccines. Total splenocytes from mice vaccinated with A) nucleic acid-LNP vaccines, B), protein vaccines, and C) live vaccines were stimulated with a RVFV Gn/Gc peptide pool, and then CD44^+^ cells were analyzed for IFN-γ, TNF-α, and IL-2 cytokine expression via flow cytometry. Data reported as % of activated (CD44+) RVFV-specific T cells expressing measured cytokines. Graphs depict mean and standard deviation per group. A two-way ANOVA was performed comparing each vaccine to its control. *P <0.05, ***P <0.001, ****P <0.0001.

## DISCUSSION

This study compares efficacy, immunogenicity, and correlates of protection of three distinct RVFV vaccine platforms (nucleic acid-LNP, protein subunit, and VSV-vectored) with a live-attenuated strain (ΔNSsΔNSm) using a stringent challenge model with a pathogenic RVFV strain. The National Institute of Allergy and Infectious Diseases (NIAID) prototype pathogen strategy involves characterizing a well-studied representative virus from viral families of pandemic potential that can be rapidly adapted to new or understudied members of the same family in case of emergence [48]. This approach was successful during the SARS-CoV-2 pandemic, where knowledge about SARS-CoV and MERS-CoV allowed for the rapid development of vaccines and countermeasures against SARS-CoV-2 [49]. RVFV is a designated prototype pathogen for the Phenuiviruses [6], and this work aimed to systematically evaluate vaccine platforms and glycoprotein antigens for their ability to protect from lethal challenge. In addition, we aimed to identify platform-specific differences and immune correlates of protection using computational methods.

We identified three vaccines that resulted in 100% protection from lethal challenge: a nucleic acid-LNP expressing the full-length Gn/Gc, a VSV-RVFV chimera expressing full length Gn/Gc, and the ΔNSsΔNSm live-attenuated strain. All other antigen formulations provided less than 100% protection at the doses tested. Interestingly, no single immunological measurement explained this hierarchy. Neither binding nor neutralizing titers at the time of challenge individually tracked with survival. In contrast, multivariable machine learning analysis identified a consistent humoral signature among the most protective vaccines: early priming of neutralizing antibody, followed by a boost-associated expansion of class-switched IgG and FcγR binding. Inclusion of Gn in the immunogen was also a feature of high-performing vaccines. The vaccines that provided complete protection also induced strong Gn/Gc-specific T cell responses, but because T cells were not included in the multivariable models and co-occurred with strong humoral immunity, their individual contribution to protection remains to be defined.

These findings challenge the idea that neutralizing antibody titers alone can serve as a gold-standard correlate of protection across all RVFV vaccines [25–29]. Platforms that elicited the highest neutralizing antibody titers (VSV-RVFV, ΔNSsΔNSm, and GnGc-FL LNP) corresponded with the highest protection against lethal RVFV challenge. However, some platforms eliciting low neutralizing titers provided moderate protection, while some vaccines which produced high neutralizing titers, including Gc-e and Gc-FL LNPs, showed comparatively low protection. Thus, while there was a trend towards neutralization titers after a single vaccine dose correlating with survival, neutralization titers evened out after two doses, making this an imperfect indicator of protection.

Our findings both corroborate and extend prior studies with nucleic acid-LNP RVFV immunogens. Full-length Gn and Gc nucleic acid-LNP construct outperformed five other truncated or single-glycoprotein constructs in immunocompromised IFNAR knockout mice challenged with an attenuated strain of RVFV [50]. Additionally, an mRNA LNP vaccine encoding RVFV Gn and Gc induced neutralizing activity in BALB/c mice, though immunogenicity was assessed by binding and neutralization alone, without Fc characterization, T cell measurements, or live virus challenge [51]. In our study, the GnGc-FL LNP vaccine was the best performer of the nucleic acid-LNP immunogens, with the highest immunogenicity and protection from lethal challenge. Similarly, the protein subunit vaccine results described here align with previous work where recombinant Gn– or Gc-RVFV glycoprotein subunit vaccines conferred immunogenicity and protection in sheep and cattle [52–54]. However, previous studies evaluated Gn and Gc as separate, co-administered immunogens, whereas here a Gn-Gc fusion protein was tested. Nevertheless, in comparison, protein subunit vaccines conferred weaker immunogenicity and protection in mice compared to other platforms containing the same antigens. The adjuvant used here with the protein vaccines, Addavax, is similar to MF59 adjuvant developed by Novartis and can induce broad Th1, Th2, and cellular responses [55]. Performance of the protein vaccines may be improved through evaluation of alternative adjuvants, as well as further engineering of the protein immunogen.

The GnGc-FL LNP and VSV-RVFV vaccines most closely rivaled the protection and immunological profile of the ΔNSsΔNSm vaccine, indicating that non-replicating and vectored platforms can match the protective efficacy of a LAV without some of its potential safety concerns [17, 27, 56]. This is relevant for populations such as immunocompromised hosts or pregnant women, for whom LAVs may be contraindicated [8, 57, 58]. Despite similar efficacy, the underlying immune responses differed by platform. ΔNSsΔNSm and VSV-RVFV elicited robust binding and neutralizing antibody titers after a single dose, with IgG subclass profiles skewed towards IgG2b and IgG2c, whereas the GnGc-FL LNP produced a more balanced subclass distribution. ΔNSsΔNSm-elicited antibodies also showed the lowest and most variable C1q binding despite strong FcyRI and FcγRIV engagement, suggesting a complement-independent, Fc receptor-mediated mechanism. Cellular immunity further distinguished the platforms as both ΔNSsΔNSm and VSV-RVFV elicited robust CD4+ T cell responses. However, only the GnGc-FL LNP elicited a strong CD8+ T cell response against the glycoproteins, indicating that a rationally designed nucleic acid-LNP vaccine can match or exceed the cellular immunogenicity of a live, replication-competent vaccine. This finding is particularly notable given that live-attenuated platforms are generally presumed to have an inherent advantage in priming CD8+ cellular responses by mimicking a natural viral infection [59]. Together, these comparisons suggest that equivalent protection can arise from partially overlapping but distinct humoral and cellular responses.

To move beyond single variable readouts, SLIDE [34], a machine learning approach that identifies explanatory latent factors underlying outcomes, was applied to identify the immune features underlying three main comparisons. This includes a comparison of vaccine platforms (platform model), survivor animals versus those that succumbed (protection model), and high- versus low-performing vaccines (performance model).

Comparing vaccines across platforms that contained both Gn and Gc, SLIDE separated all four platforms with high accuracy, indicating that platform drives a distinct impact on the humoral response that is independent of antigen. The live vaccines induced a rapid, Th1-skewed IgG2 response after a single dose. In contrast, the protein vaccine was distinguished by larger increases in humoral responses between dose 1 and dose 2 clearly relying on the boost to enhance class switching and FcγR engagement.

For the protection model, SLIDE predicted survival of individual mice better than chance although not as strongly as the other models. This makes sense given the heterogeneity of the platforms and antigens and is in line with the idea that non-serological based factors (such as T-cell mediated responses not included in the SLIDE analyses) may at least in part determine protection [30, 31]. Mice that were protected had higher levels of IgG class-switching and Fc-binding after the second dose. This is consistent with other viral vaccine studies in which the evolution of neutralizing activity occurred alongside a shift in Fc biology [60], including greater FcγR binding and complement activity upon second antigen exposure, as observed here. Non-surviving mice had lower neutralization titers after the first dose indicating that the timing of neutralizing antibody induction, rather than its eventual magnitude, distinguished protected animals and may explain neutralization titers after the second dose were not predictive of survival. By having matched data after both 1 and 2 doses of each vaccine, we were able to analyze the response trajectory rather than individual mechanistic drivers.

For the performance SLIDE model, high vaccine performance was defined mostly by increases in total IgG, IgG1, IgG3 and FcγRIIB and FcγRIII binding after boosting. Low performing arms, in contrast, were characterized by weaker initiation of class switching or smaller boost-driven gains in those groups. Both low-performing arms were Gc-only constructs (Gc-e and Gc-FL), so this analysis also captures the advantage of including Gn, in line with the univariate survival data and with the role of Gn in receptor binding [40, 41].

Because vaccine performance was assessed at the arm level rather than the individual animal level, these analyses may highlight differences between vaccine constructs rather than true correlates of protection. Although early IgG and FcγR binding magnitudes were higher in low-performing vaccine arms, class-switched IgG responses were higher in animals that survived challenge. These findings suggest that the characteristics of the early antibody response, rather than its magnitude alone, may be important for protection.

Together, our data, along with three different computational analyses, are consistent with a model in which protection from lethal RVFV challenge reflects a response trajectory more than a single parameter: early priming of functional antibody response, followed by a boost that expands class-switched IgG with broad FcγR binding, to an antigen that includes the receptor-binding portion of Gn. This model accounts for platform differences, the failure of traditional humoral titers at challenge to predict outcome, and the underperformance of the Gc-only constructs. Furthermore, this model generates testable hypotheses; for example, adjuvants or LNP formulations that accelerate early class switching may improve protein subunit and mRNA-based vaccines.

T cell responses were not included in the SLIDE models that discriminate platforms that perform well versus poorly and may account for part of the variation in survival that the humoral features did not explain. The vaccines that provided complete protection induced strong Gn/Gc specific T cells as well as strong humoral immunity, making it difficult to separate their contributions. Humoral immunity alone can be a correlate of protection in the context of RVFV infection [25–29, 61], but data are limited and T cells might be important when antibodies are less effective or present in low amounts. In addition, T cell responses to RVFV in C57BL/6 mice are mostly directed toward the nucleocapsid protein [30], whereas this study focused on the glycoprotein immunogens. T cell assays used a peptide pool representing the entire Gn/Gc protein, but several immunogens expressed only partial glycoproteins that may lack known immunodominant epitopes in C57BL/6 mice [31, 62], so lower T cell magnitudes are expected for these constructs and cross-construct comparisons should be interpreted accordingly. Defining the T cell contribution to RVFV vaccine-mediated protection also has translational relevance, as RVFV-specific T cell responses targeting N, Gn, and Gc have been detected in humans up to 24 years after vaccination with a formalin-inactivated vaccine [63].

This study has several limitations. The VSV-RVFV vaccine contains the NSm protein, while the nucleic acid-LNPs, protein subunit, and ΔNSsΔNSm vaccines all lack NSm. Because NSm serves as an antigen within itself and is known to impact immune responses [24, 64], differences in isotype profiles or titers between VSV-RVFV and other vaccines cannot be attributed solely to the vaccine platform or antigen formulation and may instead reflect, at least in part, the impact of the NSm protein. That said, NSm is generally considered to dampen rather than enhance immune responses, so comparisons involving VSV-RVFV should be interpreted with this caveat in mind.

To enable direct comparisons across platforms, only a single vaccination regimen was tested. Additionally, each vaccine platform and antigen construct was evaluated at a single, relatively high dose, and a dose-range study was not performed. As a result, the minimal protective dose for any given construct cannot be determined, and the platform– and antigen-dependent differences noted here might change at lower doses, which future dose-down studies will address. This is a particularly important gap given that dose-dependent effects have been reported for RVFV vaccine candidates hRVFV-4s and ChAdOx1 RVF, where lower doses yielded weaker responses [18, 19, 65]. The varied antigens and platforms may have different kinetics of expression that are not accounted for here. Additionally, the durability of protective immunity was not assessed here. Ongoing studies are examining whether durability of protection and immunogenicity differs across platforms. Although the Fc features associated with protection here were defined by binding assays, we did not directly test Fc-mediated effector functions. Future studies using functional assays or Fc-null variants will be important to establish whether these responses are mechanistically required.

The multivariable analyses also have some limitations. First, sample sizes were somewhat limited, particularly for the low-performing arms, as there were only 2 low-performing candidates. However, this was mitigated by the fact that SLIDE is specifically built for high-dimensional data (data where the features significantly exceed the number of samples). Second, FC_42/21_ features combine baseline and boost effects, and antibody responses were only measured at D21 and D42, limiting resolution of response kinetics. Third, only humoral measurements were included, so T cell contributions could not be assessed, and sex differences were not evaluated in the pooled animal-level analyses. Finally, these analyses move beyond biomarkers to the inference of explanatory factors that suggest potential mechanisms. To establish causality, further mechanistic validation through actual perturbation experiments is necessary. This is the focus of ongoing and future work.

In conclusion, this study provides a direct, head-to-head comparison of nucleic acid, protein subunit, VSV-vectored, and live-attenuated vaccine platforms for RVFV, integrating clinical outcome and analyses of humoral and cellular responses in a murine model. These data, supported by multivariable machine learning analyses, suggest that protection against RVFV is not governed by a single immune parameter, but by the timing and coordination of neutralizing antibody induction, class-switched IgG expansion with FcγR engagement, and likely antigen-specific T cell immunity, which are shaped by platform and antigen design in ways not previously appreciated in single-platform studies. Nucleic acid and VSV-vectored RVFV vaccines, particularly those incorporating the full-length Gn/Gc glycoproteins, can achieve protection equivalent to a live-attenuated vaccine without population-specific contraindications inherent to live attenuated vaccines.

The novelty of these findings is both technological and conceptual. Technologically, assays to measure RVFV-specific IgG subclasses and binding to FcRs have only recently been developed [33]. Conceptually, the application of SLIDE helps move beyond the identification of correlates to explanatory factors that underlie platform-specific differences. These results may offer a generalizable framework for the broader field of bunyavirus vaccinology by defining which antigen configurations and immune correlates may drive protection against a well-characterized prototype pathogen. As RVFV continues to expand to new geographic regions and outbreaks grow more frequent, the platform and antigen-specific insights presented here provide a path forward for translating next generation RVFV vaccine candidates towards human clinical trials, and for building an adaptable, cross-platform vaccine pipeline that is needed for pandemic preparedness.

## MATERIALS AND METHODS

### Nucleic Acid-LNP Vaccine Design

The mRNA-LNP vaccine constructs were designed as illustrated in Supplemental Figure 1B. The mRNA sequences were based on the ZH501 strain of RVFV (GenBank DQ380200.1) and codon-optimized for expression in mice. Each construct contained identical 5′ and 3′ untranslated regions (UTRs) from human hemoglobin subunit alpha 1 (HBA1; RefSeq NM_000558.5), a Kozak sequence, and a signal peptide sequence, followed by the open reading frame (ORF) encoding the respective Gn or Gc antigen, as outlined in Supplemental Figure 1B. In vitro transcribed (IVT) mRNAs were produced by GenScript with a Cap1 structure, a poly(A) tail, and complete (100%) substitution of uridine with N1-methylpseudouridine. The IVT mRNAs were purified using a silica membrane-based, research-use-only (RUO) method, and subjected to GenScript’s standard research-grade quality control. The mRNAs were then encapsulated in lipid nanoparticles (LNPs) formulated with SM-102 and supplied in 1 mM sodium citrate buffer (pH 6.5).

5’UTR: 56 nt; ACATTTGCTTCTGACACAACTGTGTTCACTAGCAACCTCAAACAGACACCGCCACC; 3’UTR: 111 nt; GCTGGAGCCTCGGTGGCCTAGCTTCTTGCCCCTTGGGCCTCCCCCCAGCCCCTCCTCCCCTTCCTGCACCCGTACCCCCGTGGTCTTTGAATAAAGTCTGAGTGGGCGGCA.

### Protein Vaccine Design

Protein vaccines were administered adjuvanted 1:1 by volume with Addavax (Invivogen vac-adx-10). Ectodomains of Gn and Gc (amino acids 154–469 and 691–1114, accession number DQ380200 derived from ZH501) were cloned into pHLsecHis vector with incorporation of a flexible 44 (GGSGLVPRGSGGGSGGGSWSHPQFEKGGGTGGGTLVPRGSGTGG) and 15 (GGSGLVPRGSGGGSG) amino acid linkers to construct Gn44Gc and Gn15Gc, respectively. RVFV Gn-Gc linker constructs were expressed in Expi293F (GnTI-) cells and purified using affinity and size-exclusion chromatography. Expi293F (GnTI-) cells at a density of 2 × 10^6^ cells/ml (400 mL culture) were transfected with individual plasmids following manufacturer’s instructions (Gibco, cat A14525). After 18–22 h of transfection, the cultures were supplemented with Expifectamine enhancer 1 and enhancer 2. On day 3, supernatants were collected, centrifuged (12,096 × g, 30 min), and immobilized on Ni-Sepharose Excel resin (Cytiva, cat 17371203), washed with 20mM Tris (pH 8) buffer supplemented with 500mM NaCl, 20 mM imidazole, 5 mM β-mercaptoethanol and the protein was eluted using buffer supplemented with 300 mM imidazole. Proteins were subsequently purified using anion exchange followed by size exclusion columns using Superdex 200 16/600 (GE Life Sciences) in a final buffer containing 20mM HEPES (pH 7.0), 150 mM NaCl, 1 mM TCEP, and 2 mM CaCl2. Purity of proteins was determined by Coomassie blue staining of SDS-PAGE.

For the control protein vaccine targeting the HA region of H1 Influenza, Expi293F or 293F cells were maintained at 37°C with 8% CO2 in Expi293 or FreeStyle293 Expression Medium supplemented with penicillin and streptomycin (ThermoFisher). The sequence of the A/Solomon Islands/03/2006 (H1N1) hemagglutinin (HA) ectodomain (GenBank accession number EU100724) was codon optimized (IDT), synthesized (IDT) and subcloned into a modified pVRC8400 vector encoding a T4 fibritin (foldon) trimerization tag and a 6xHis tag [66]. These are full length soluble HA ectodomains (HA FLsE). A mutation that was acquired during propagation of the A/Solomon Islands/03/2006(H1N1) viruses in eggs, Q226R (H3N2 numbering), was reverted to the circulating Q226. Recombinant HA FLsE were expressed and purified as previously described [66].

### VSV Vaccine Design

Recovery of recombinant VSV-eGFP and VSV-eGFP-RVFV-M was performed as previously described [67]. Briefly, a gene fragment containing the RVFV strain ZH501 medium segment ORF sequence (GenBank accession number DQ380200.1) was purchased from Twist Biosciences. To generate VSV-eGFP-RVFV-M, the native VSV glycoprotein G was replaced with the RVFV medium-segment ORF. The pVSV-eGFP(+) plasmid, which contains the VSV antigenome and an eGFP reporter in the first position, was digested to create the pVSV-eGFP-RVFV-M plasmid. BSRT7 cells were infected with vaccinia virus (vTF7-3) at a multiplicity of infection (MOI) of 3 for 1 hr, then transfected with the pVSV-eGFP-RVFV-M plasmid and T7-expression helper plasmids encoding VSV N, P, L, and G (Lipofectamine 2000, Invitrogen, 11668027). After incubation for 4-6 hr at 37°C, the medium was replaced with DMEM supplemented with 2% (v/v) FBS and 20 mM HEPES (Sigma-Aldrich, H3375). Cells were incubated for a further 3 days at 34°C with 5% CO2. The virus-containing supernatant was harvested, clarified by centrifugation, and passed through a 0.22 µm filter. Individual virus clones were isolated through agarose plugs and propagated on BSRT7 cells in the presence of 40 µg/mL cytosine arabinoside (AraC, Sigma-Aldrich, C1768) to generate p1 stocks.

To confirm rescue of the correct sequence, RNA was extracted from infected cells using TRIzol Reagent (Invitrogen, 15596018). The RVFV M ORF was amplified from the RNA via RT-PCR (Qiagen One-Step, QIAGEN, 210212) using M-segment-specific primers. The resulting cDNA was gel-extracted and verified by Sanger sequencing. The construction and use of VSV-eGFP-RVFV-M were approved by the Washington University School of Medicine Institutional Biosafety Committee at Biosafety Level 2. Purification of recombinant VSV was performed by infecting BSRT7 cells at near confluence with an MOI of 3. After adsorption, the inoculum was replaced with OptiMEM, and the cells were incubated at 34°C for 48 hr. The virus in the supernatant was first pelleted by centrifugation at 41,692 rcf for 90 min at 4°C using a Beckman Coulter Optima XPN-100 Ultracentrifuge equipped with a Type 70Ti rotor. After aspirating the supernatants, the pelleted virus was resuspended overnight on ice at 4°C in 0.5 mL of NTE buffer (0.1 M NaCl, 1 mM EDTA, 0.01 M Tris, pH 7.4). The virus was then further purified using a 15-45% (w/v) sucrose gradient and ultracentrifuged for 3 hr at 150,920 rcf. The visible virus band was collected via side-puncture in minimal volume and dialyzed overnight in phosphate buffered saline (PBS) with a Slide-A-Lyzer Dialysis Cassette (ThermoFisher Scientific, 66005). The dialyzed virus was then stored at –80°C in 50 µL aliquots until needed. The purity and correct incorporation of the RVFV glycoproteins in the viral particle were assessed by analysis on a low bis-acrylamide gel.

### Murine studies

All animal work was conducted under protocol #24115814 approved by the University of Pittsburgh’s Institutional Animal Care and Use Committee. For all experiments, 6-week-old C57BL/6 mice (male and female) were purchased from Jackson Laboratory. For all bleeds (pre-vaccination, pre-boost D21, and pre-challenge D42), mice were anesthetized under inhaled isoflurane (2.5%) and bled via submandibular venipuncture into serum separator tubes (BD 365967). All blood was processed by spinning in a refrigerated tabletop centrifuge at 10,000 x g for 2 minutes, and serum was collected and stored at – 80C until testing in immunogenicity studies as outlined below. On vaccine and boost days, vaccines were diluted in PBS, and mice were vaccinated via an intramuscular (IM) injection (50 mL) in the right thigh muscle and monitored daily for three days for signs of weight loss or distress following vaccination. Mice designated for T cell assays were euthanized approximately 21 days post-boost via an isoflurane overdose and cervical dislocation. Spleens were harvested and splenocytes were isolated as previously described [68] and frozen in liquid nitrogen until assaying. Of note, three female mice in the ΔNSsΔNsm vaccinated group demonstrated signs of clinical disease including weight loss and seizing 12-18 days post initial vaccination, consistent with encephalitis. We attribute this unexpected result to the route of immunization (IM) as the majority of prior studies involving ΔNSsΔNsm were performed via footpad administration and did not result in lethal disease [25, 69]. Furthermore, a recent study reported evidence of sporadic CNS disease following IM vaccination with live-attenuated RVFV in adult mice [70]. These mice were euthanized prior to challenge and are therefore excluded from the survival and immunological analyses. Mice vaccinated with other constructs did not demonstrate overt signs of illness or toxicity.

### Viruses

All work with wildtype infectious RVFV was completed with approval by the Federal Select Agent Program (FSAP) under BSL-3 conditions in the Regional Biocontainment Laboratory (RBL) at the University of Pittsburgh using approved biosafety protocols. RVFV ZH501 was rescued through a reverse genetics system kindly provided by Stuart Nichol at the Centers for Disease Control and Prevention (CDC). RVFV DelNSs/DelNSm (ΔNSsΔNSm) with and without the fluorescence reporter ZSG in the open reading frame of NSs was generated using reverse genetics as previously described [71]; the system was kindly shared by Dr. Cesar Albarino, USA CDC.

### Enzyme linked immunosorbent assays (ELISA)

Maxisorp plates (ThermoFisher, #442404) were coated with 50 ng per well of RVFV Gn44Gc diluted in PBS and incubated overnight at 4°C. Plates were blocked with 5% skim milk (RPI, #M17200) in PBST (PBS with 0.1% Tween-20) for 1 hour at 37°C. Serum samples were serially diluted in block. Diluted serum samples were incubated on plates for 2h at 37°C. Plates were washed 3 times in PBST then incubated with anti-mouse HRP (Jackson ImmunoResearch, #715-035-150) diluted 1:5000 in block for 1 hour. Following 3 PBST washes, TMB (Seracare, #5120-0050) was applied, then reaction was stopped with TMB Stop (Seracare, #5150-0021) and plates were read at 450 nM on a Cytation 5 (Biotek). Data were analyzed in Excel and the endpoint titer was defined as the greatest dilution of serum at which the optical density (OD) was greater than the average plus 3 standard deviations (SD) of the pre-bleed sample.

### Focus reduction neutralization assay (FRNT)

Serum samples were serially diluted in DMEM (Corning, 10-013-CM) and then mixed with an equal volume of ΔNSsΔNSm-ZSG RVFV that had been diluted in DMEM with 10% FBS (DMEM10) to a concentration of 2000-4000 foci per mL. This serum/virus mix was incubated at 37°C for 1 hour then 100µl (equivalent to 100-200 foci per well) was placed onto Vero E6 cells that had been plated the day prior at 2×10^4^ per well. Following an additional 1h incubation at 37°C, the inoculum was removed and replaced with an overlay of 1.5% carboxymethylcellulose (Sigma, C4888) in 1X MEM with 5% FBS and 0.5X antibiotic/antimycotic. After an 18-hour incubation period, the overlay was removed, the plates were washed twice in PBS and then fixed in 10% formalin for 20 min. Following the PBS wash, the plates were imaged and foci were counted on an ImmunoSpot S6 Ultra M2 Analyzer (CTL). Data were analyzed in Excel and the titer was defined as the dilution at which 50% (FRNT_50_) or 80% (FRNT_80_) of the input foci were neutralized, based upon virus alone control wells.

### IgG subtyping and Fc array assays

RVFV Gn44Gc and BSA proteins were coupled to magnetic microspheres of 2 different bead regions (Luminex, #MC10019-04 and MC10039-04) via carbodiimide coupling as previously described [33]. The multiplex isotype, FcR, and complement array assays were performed as previously described [33]. Briefly, 1:5000 and 1:500 dilutions of all sera samples were prepared. The 1:5000 dilution was used for detection of total IgG, IgG1 (all vaccines except the live vaccines), and IgG2c (live vaccines only), whereas the 1:500 dilution was used for detection of IgG1 (live vaccines), IgG2b, IgG2c (all vaccines except the live vaccines), IgG3, binding to the four FcγRs, and binding to complement component C1q. The diluted serum was incubated with the protein-coupled beads and various PE-conjugated detection reagents were used to determine the isotype profile of the antigen-specific antibodies and their ability to bind the four murine FcγRs and C1q. PE fluorescence was detected using the Bio-Plex 200 (Bio-Rad). The median fluorescent intensity (MFI) of the BSA-coupled beads and pre-vaccine serum samples were used to subtract background from the MFI values for the Gn/Gc-coupled beads. Values less than 1 MFI following background subtraction were defined as 1. All MFI values were then multiplied by their dilution factor and log transformed. The limit of detection (LOD) was set at the respective dilution factor.

### T cell assays

Cryopreserved splenocytes (2×10^6^ cells/condition) were suspended in negative, positive or experimental stimulation mix and incubated at 37°C 5% CO_2_ for 6 hours. Stimulation mixes contained RPMI (Gibco #72400-047) with 10% FBS (Gibco #16000-044), 10µg/mL Brefeldin A (eBioscience #00-4506-51) and DMSO (Sigma #D2650) (negative group), or 2µg/ml of each peptide of a GnGc pool (custom, Proteogenix) consisting of 15mers with 11mer overlaps of the entire protein (experimental group) or 1x stimulation cocktail (Biolegend#423301) (positive group). Cells were washed in PBS then incubated in Live/Dead Near IR (Invitrogen# L34976A) diluted 1:500 for 10 min. Cells were washed in flow buffer (PBS (Gibco#10010-049) with 2% FBS) and then stained with the following antibodies: AF488 anti-mouse CD3 (BioLegend #100210), PE/Cy7 anti-mouse CD8a (BioLegend #100722), BV421 anti-mouse/human CD44 (BioLegend #103039), BUV395 anti-mouse CD4 (BD Biosciences #568375) and APC/Cy7 anti-mouse CD19 (BioLegend #115530) in a 30min RT incubation. After two washes in flow buffer cells were fixed in BD FixPerm (BD Biosciences #51-2090KZ) for 20 min, then washed twice in 1X BD Perm/Wash prior to intracellular staining with the following antibodies: PE anti-mouse IFNg (BioLegend #505808), APC anti-mouse TNFα (BD Biosciences #554420) and BV605 anti-mouse IL-2 (BioLegend #503829) in a 45 min RT incubation. Cells were washed again before acquisition on an LSR2 (see gating strategy in Supplemental Figure 8). Data were analyzed using FlowJo; Boolean gating was used to evaluate polyfunctionality. Virus specific population frequencies were derived by subtracting the value obtained in DMSO conditions from that obtained in GnGc stimulated conditions; values less than zero are plotted at zero. Data were then visualized by plotting in GraphPad. All statistical comparisons were performed using 2-way ANOVA with post-hoc comparison to a platform-relevant vaccine control.

### Statistical analyses (univariable data)

Graphpad (Prism, version 11) was used for all statistical analyses as noted in Figure legends.

### Data preprocessing for machine learning-based analyses

Data from all different experimental cohorts were triaged into a single comma-separated values (CSV) data matrix “**X**_raw_” for pre-processing the data required for machine learning analyses, with each row representing a specific mouse from a specific experimental cohort and columns representing features, which are the assay readouts at a specific timepoint. The following described preprocessing is specific for the SLIDE technique. For SLIDE analyses, a subset of the dataset which contain those mice which had all the 26 humoral measurements, which are the features for SLIDE, (13 readouts, 2 timepoints) was considered (n=161). T-cell assay readouts were not included in the SLIDE analyses. Since SLIDE requires all the features to be independent of each other, D42 data were converted into FC_42/21_, which transforms the dependent features into independent fold change features. To scale the data appropriately, all features were log2(1+x)-transformed, providing the preprocessed feature/data matrix “**X**_preprocessed_^”^.

### Input Generation for SLIDE Models

For analyzing datasets with SLIDE, we need two inputs, input data matrix, represented as “**X**” and the outcome/response variable represented as “y”. The preprocessed data **X**_preprocessed_ was checked for zero standard deviation feature columns to be removed prior to any SLIDE analyses, but all feature columns cleared this filter, so no features were dropped. The subsequent analyses utilize various subsets of this preprocessed dataset **X**_preprocessed_ (n=161), depending on the analysis task. From the preprocessed dataset **X**_preprocessed_ (n=161), the mice which were challenged were pulled out, which provided the SLIDE input matrix or “**X**_protection_” (n=108) for correlates of protection analyses. The outcome/response variable or “y_protection_” for the protection dataset is the survival status of the mice, with 1 representing survival and 0 representing succumbed. Using the data in the protection cohort, we compute the survival percentages of all the vaccine constructs from this dataset. Based on the computed survival percentages, we categorize the vaccine constructs as either high-performers (survival percentage >70%) or the low-performers (survival percentage <40%). This categorization serves as the outcome/response variable or “y_performance_”, and the input matrix “**X**_performance_” (n=108) is the same as the protection dataset. This collective input, referred to as the performance dataset, is used for SLIDE-based discrimination analysis of high-performing against low-performing vaccine constructs. Finally, from the preprocessed dataset, **X**_preprocessed_ only the mice vaccinated with the following 4 vaccine constructs – Gn44Gc LNP (n=18), Gn44Gc protein (n=19), VSV-RVFV (n=15), and ΔNSsΔNSm (n=17) were utilized to create the platform dataset input matrix “**X**_platform_” (n=69). For comparison of the platforms, 4 different SLIDE models were trained, one for each vaccine, where the input matrix, “**X**_platform_” is kept constant, but the outcome/response variable “y_platform_” for each vaccine construct is its respective indicator function (y_platform_=1 if mouse is vaccinated with the respective vaccine construct, and y_platform_=0 otherwise).

### SLIDE Method

For analyzing the datasets (**X**,y) that were generated, SLIDE [34], an interpretable machine learning method which has robust identifiability and guarantees and has been leveraged across multiple data contexts, was used [34–39]. SLIDE first utilizes LOVE [72], an overlapping clustering technique, to decompose the input/feature matrix ‘**X**_p_×_n_’ following an FDR-control step and removal of features which have zero standard deviation. Here ‘n’ is the number of samples, ‘p’ is the number of features. The input/feature matrix ‘**X**_p_×_n_’ is decomposed into the matrix product of loading matrix ‘**A**_p_×_k_’ and latent factor matrix ‘**Z**_k_×_n_’ plus an additional noise/error term ‘**E**’. The loading matrix ‘**A**_p_×_k_’ governs the contribution/loading of each feature to each latent factor. The latent factor matrix ‘**Z**_k_×_n_’ is a representation of all samples by their latent factor values. Here ‘k’ is the number of latent factors identified, which is not known a priori and is estimated by LOVE. LOVE guarantees unique identifiability of latent factors. LOVE’s decomposition of the feature matrix is governed by the tuning parameters delta (δ) and lambda (λ), which are hyperparameters for SLIDE. The tuning parameter delta controls the number of latent factors ‘k*’*, and the tuning parameter lambda controls the sparsity of latent factors. The next step in SLIDE is given the decomposition, the latent factors Z_i_, i=1,…,k (represented by the k columns in the latent factor matrix **Z**) are then used in a latent factor regression setting, where ‘y’ represents the outcome/response variable for the regression model. The latent factor regression approach comes with unique statistical guarantees regarding inference, and multivariate FDR control using a modern method for multi-collinear data (called ‘knockoffs’) [73]. The full SLIDE model utilizes both the standalone significant and the significant interaction pairs (the significant interacting latent factors are also considered significant latent factors, just not standalone significant) to predict the outcome/response variable y. Finally, k-fold cross-validation (CV) with ‘m’ replicates is used to evaluate the performance of the model and AUROC (or AUC) is used to benchmark the classification/regression performance of the SLIDE model. Typically, a smaller sample of CV replicates is used to optimize the key hyperparameters of delta and lambda governing SLIDE models post hoc. The SLIDE model with the optimal set of hyperparameters is taken forward for a full rigorous CV run.

### SLIDE hyperparameter optimization and significant LF selection

Each of the generated input datasets (**X**,y) were analyzed through SLIDE. For the protection (**X**_protection_,y_protection_) and performance datasets (**X**_performance_,y_performance_), the optimal set of delta and lambda hyperparameters were chosen by choosing the models which had the highest validation AUROC for the smaller sample of 10-fold CV replicates. SLIDE models on the platform datasets (**X**_platform_,y_Gn44Gc LNP_/y_Gn44Gc protein_/y_VSV-RVFV_/y_ΔNSsΔNSm_) were jointly optimized in order to obtain a consensus set of hyperparameters. The joint optimization was done to make the latent factor decomposition to be identical across all the four platform SLIDE models (due to the identifiability guarantees of LOVE decomposition). The four platform SLIDE models may only differ by which latent factors are considered significant for an individual model (and also by few low contribution members of the LFs), as significance is determined using the outcome/response variable y_platform_, which is different for different vaccine constructs/platforms. The target FDR and selection frequency parameter (spec) were set to be 0.2 each, and the number of knockoff repeats was set to be 1,000. Rigorous 10-fold CV with 20 replicates was performed on all the optimal SLIDE models (models with optimal set of hyperparameters). The rigorous 10-fold, 20 replicate CV validation AUROC values for all the optimal SLIDE models are represented as box plot.

For consistency in visualization and subsequent interpretation, Cliff’s delta quantification and 95% confidence interval (CI) estimation was performed on SLIDE models [74]. Cliff’s delta quantifies the effect size of each of the significant standalone significant latent factor in discriminating between groups of outcomes. For SLIDE models with more than two significant latent factors (this excludes the SLIDE model on performance dataset, and the SLIDE models on all platform datasets), top two significant latent factors as per the absolute value of Cliff’s delta were carried forward for analysis. Standalone significant LFs for the optimal SLIDE model on the performance dataset, LF1_performance_ and LF2_performance_ were chosen this way and the third standalone significant latent factor LF3_performance_ was dropped from the analysis. The protection dataset’s optimal SLIDE model had only two standalone significant factors, so no further selection was required. For optimal SLIDE models on the platform datasets, the two standalone significant latent factors which were shared across all the four optimal SLIDE models were chosen unambiguously.

### Latent space visualization through scatter plots

For all the optimal SLIDE models, we visualize the latent space generated by the chosen two standalone significant latent factors. Each point represents an individual mouse, with x– and y-axes representing the standalone significant LF1 and LF2 values respectively. Each point is colored by its outcome/response label. For the analysis concerning platform-specific differences, the two shared standalone significant latent factors were used directly as a supervised clustering embedding, and the mice/data points are colored by vaccine construct.

### Standalone significant latent factors represented as correlation networks

For the optimal SLIDE models, the chosen standalone significant latent factors are shown as correlation networks. Each standalone significant latent factor is represented by a single network, drawn inside a circle. Nodes represent the member features having non-zero loading/contribution to the latent factor, assigned by the loading matrix A. Edges are Spearman correlations between the corresponding features across mice. An edge is drawn only if it exceeds both an effect-size cut-off and a false-discovery threshold: the permutation p-value (2,000 permutations) of each pair within a network was adjusted by the Benjamini–Hochberg method and had to be < 0.05, and |ρ_s_| had to be ≥ 0.5 (platform and performance analyses) or ≥ 0.3 (protection analyses; a lower cut-off was used here so that the weakly intercorrelated FRNT factor retained visible edges).

### Unsupervised Analysis

To get a sense of the humoral assay measurement landscape across all the different vaccine constructs and platforms, unsupervised clustering was performed using UMAP (Uniform Manifold Approximation and Projection) [75]. 2-D scatter plots were generated representing each mouse as an individual point, with spatial coordinates representing its UMAP1 and UMAP2 embeddings. UMAP plotted mice are colored by the platform of the vaccine construct and by their individual vaccine constructs. Dynamics of an individual assay are represented via assay trajectory plots. The plots represent absolute measurements (no transformation). Day 0 value is set to be the limit of detection value. Each mouse’s trajectory is represented with a faint trajectory line, colored by its survival status label. The aggregate trajectory for both the labels (succumbed and survived) obtained by taking the median of all values for mice within the same survival outcome group is shown with a bolded trajectory line, colored by the label.

### Software used for computational analysis

SLIDE analyses were run in R (v4.4.0) with SLIDE package (v0.1.1) and the knockoff (v0.3.6), glmnet (v5.0) and pROC (v1.19.0.1) packages. Cliff’s delta analyses used the effsize (v0.8.1) package. Correlation networks used igraph (v2.1.4) and ggplot2 (v4.0.3). UMAP plots were generated using Python (v3.12) with umap-learn (v0.5.12), scikit-learn (v1.7.2), numpy (v2.2.6) and pandas (v2.3.3). The summary table of the protection dataset and FRNT trajectory plots used matplotlib (v3.10).

### Data availability

Immunologic and survival data from all experiments are available in Immport under accession (#TBD) in accordance with NIH data sharing policies for U19A1181984.

## ACKNOWLEDGEMENTS

The authors would like to thank Stacey Barrick and Dr. Kim Bunce for animal study coordination, as well as Dr. Lisa Drewry and extended members of the R2P2 ReVAMPP group for ongoing advice and assistance. The team also thanks the University of Pittsburgh Department of Laboratory Animal Research (DLAR) and Regional Biocontainment Laboratory (RBL) staff who supported this work. This work was funded by the following awards from the National Institutes of Health, National Institute of Allergy and Infectious Diseases (NIH/NIAID): U19 AI181984 (PI Whelan), T32 AI049820 (R.E.R.), F32 AI191453 (R.E.R.) and UC7 AI180311 (PI Duprex) to support the Operations of the University of Pittsburgh RBL within the Center for Vaccine Research. This research was also supported in part by the University of Pittsburgh Center for Research Computing and Data (RRID:SCR_022735). Specifically, this work used the HTC cluster, which is supported by NIH (S10OD028483). Work performed in the Unified Flow Core Facility (RRID:SCR_025102) and services and instruments used in this project were graciously supported, in part, by the University of Pittsburgh, Department of Immunology. Graphical abstract was made using BioRender.

Author contributions were defined according to the NISO CRediT roles are as follows: conceptualization (RER, JD, AKM, ALH); data curation (RER, AMD, SVS, KAC, AMV, AKM); formal analysis (RER, AMD, SVS); funding acquisition (WPD, SPJW, DWL, GKA, JD, AKM, ALH); investigation (RER, AMD, SVS, KAC, CLQ, AMV, AMK, AJB, BAS, JJM, GRR); methodology (RER, AMD, AKM, ALH); project administration (WPD, SPJW, DWL, GKA, JD, AKM, ALH); resources (MCP, DCdAC, DAP, DLD, FF, KRM, SPJW, DWL, GKA, JD, AKM, ALH), software (SVS, AMV, JD), supervision (WPD, SPJW, DWL, GKA, JD, AKM, ALH); validation (RER, AMD, SVS, AMV, JD, AKM, ALH); visualization (RER, AMD, SVS); writing – original draft (RER); and writing – review and editing (RER, AMD, SVS, JD, AKM, ALH).

## FIGURE LEGENDS

**Supplemental Figure 1:**
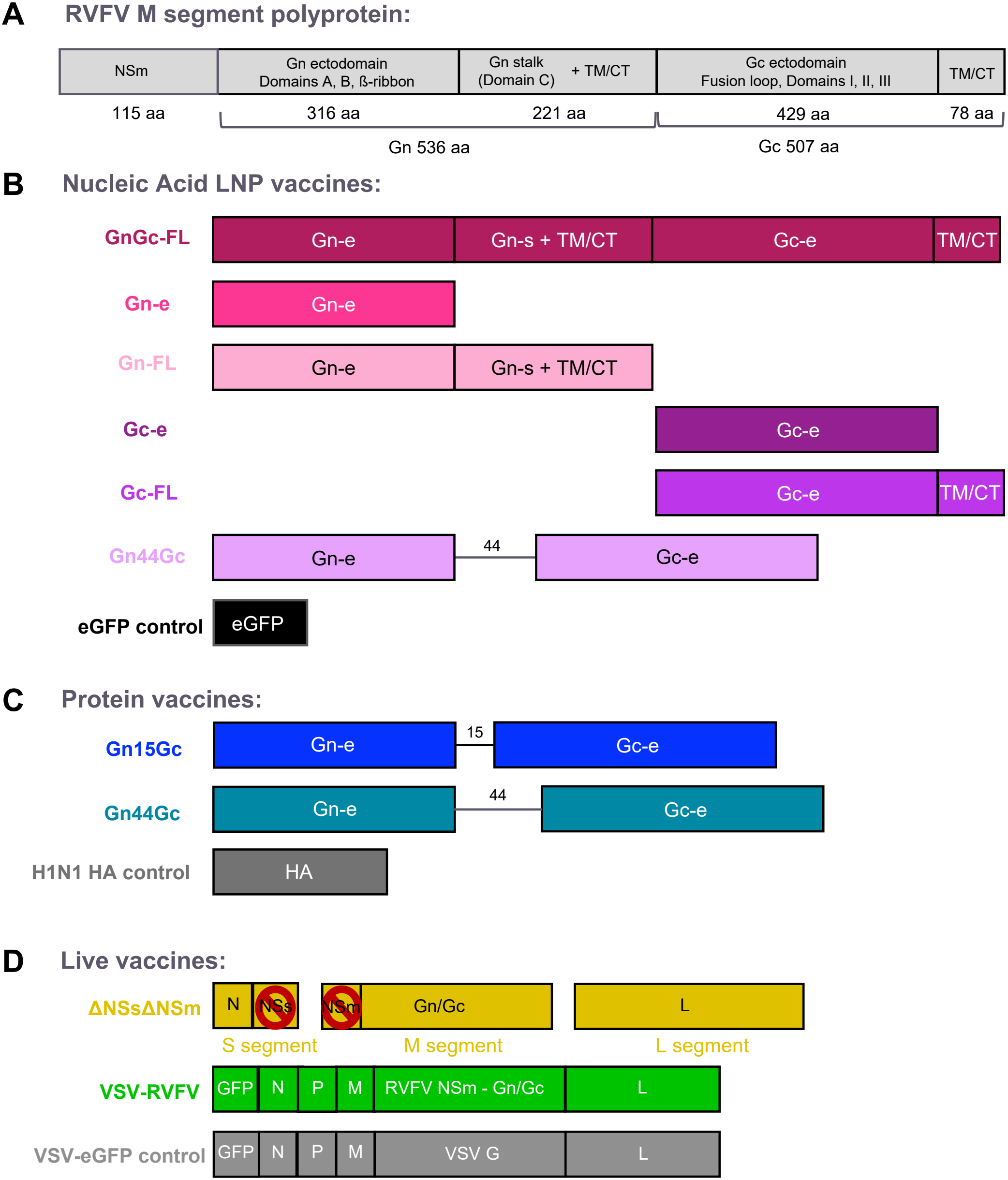
Vaccine constructs. A) Diagram of the medium M segment of the RVFV genome, highlighting the Gn and Gc glycoproteins targeted in vaccine constructs. NSm = non-structural protein on M segment, TM/CT = transmembrane domain and cytoplasmic tail. B) The nucleic acid LNP vaccine constructs incorporated various portions of the RVFV glycoproteins (without NSm). The control LNP expressed eGFP protein. FL= full length, e = ectodomain, s = stalk. C) Diagrams of the protein subunit vaccines containing the Gn and Gc ectodomains (Gn-e and Gn-c, respectively), each linked with a glycine serine linker of varied lengths (either 15 or 44 amino acids for Gn15Gc and Gn44Gc, respectively). A control protein vaccine targeting the hemagglutinin protein of H1N1 influenza. D) Overview of the live vaccines. LAV ΔNSsΔNSm consists of the parental ZH501 sequence with the NSs and NSm coding regions deleted. VSV-RVFV contains the VSV N, P, M, and L regions, GFP, and the RVFV M segment in place of the VSV G protein. Control VSV construct containin the parental VSV G. Note: constructs are not drawn to scale.

**Supplemental Figure 2:**
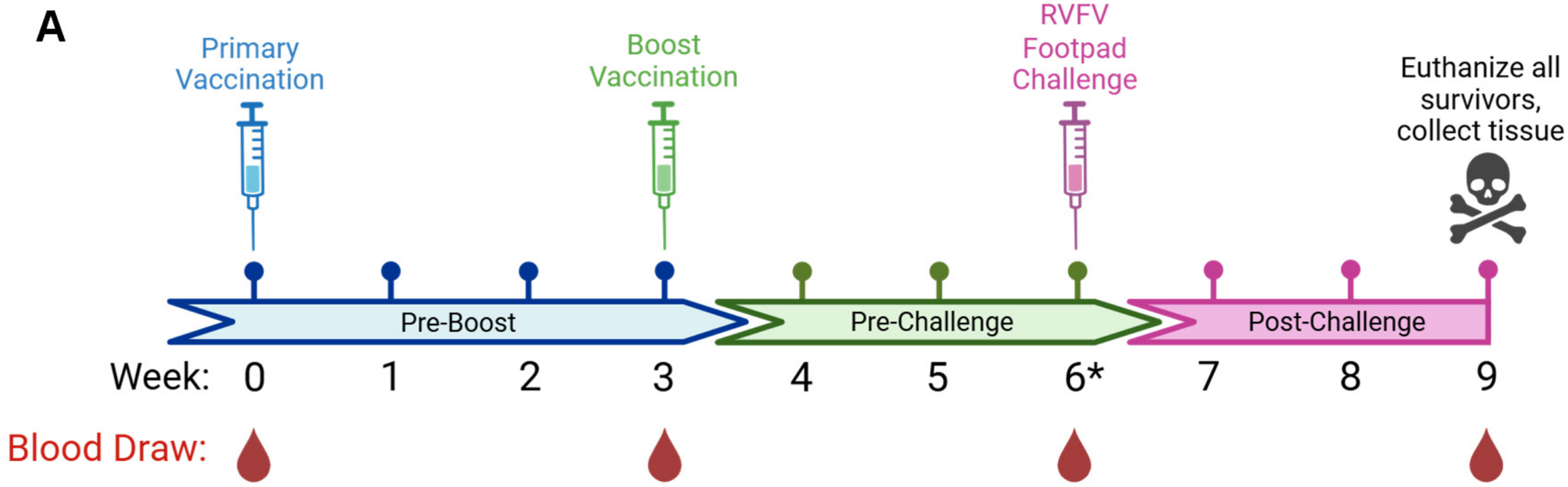
Vaccination Strategy. Six-week-old male and female C57BL6 mice were vaccinated via intramuscular (IM) injection in the right thigh muscle six weeks prior to challenge, then boosted three weeks later in the same manner. Mice were challenged via footpad (FP) infection with 20 plaque forming units of wildtype RVFV (ZH501 strain). Blood was collected via cheek bleed at pre-vaccine, pre-boost, and pre-challenge timepoints for immunological analyses. A subset of mice were euthanized at the time of challenge (*) for the collection of splenocytes for T-cell analyses. All challenged mice were monitored for signs of disease and survival to study endpoint (21 days post challenge). This image was created using BioRender.

**Supplemental Figure 3:**
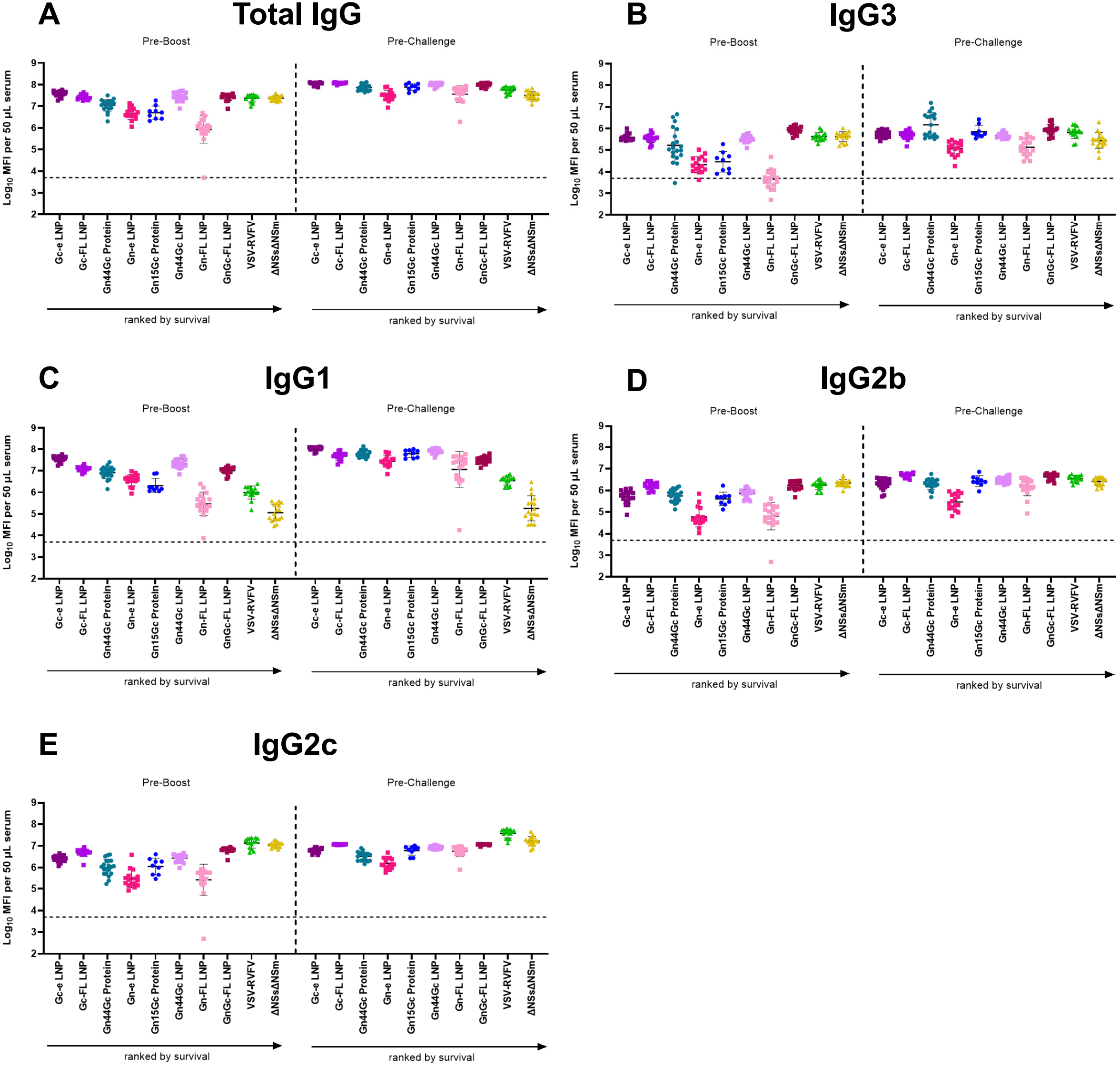
Total IgG and IgG Class Switching. Pre-vaccine, pre-boost and pre-challenge serum samples were analyzed to determine which IgG antibody isotypes were elicited by each vaccine. Microspheres coupled to RVFV Gn/Gc or BSA were incubated with serum, and then bound antibodies were detected with anti-isotype PE reagents. The magnitude of (A) Total IgG, (B) IgG3, (C) IgG1, (D) IgG2b, and (E) IgG2c subclasses for the Gn/Gc-specific antibodies was determined and graphed in order of survival outcome. BSA and pre-vaccine controls were used to subtract background PE fluorescence as measured by the Bio-Plex 200. The median fluorescent intensity (MFI) of the Gn/Gc beads was multiplied by the corresponding dilution factor for each measurement and log transformed. The limit of detection (LOD) is represented by a dashed line and a dotted line. The dashed line represents a LOD of 5000 for Total IgG, IgG1 (everything except live vaccines), and IgG2c (live vaccines only). The dotted line presents a LOD of 500 for IgG3, IgG1 (live vaccines only), IgG2b, and IgG2c (everything except live vaccines). Graphs depict geometric mean. Vaccine groups are arranged on the x-axis based on survival from left to right.

**Supplemental Figure 4:**
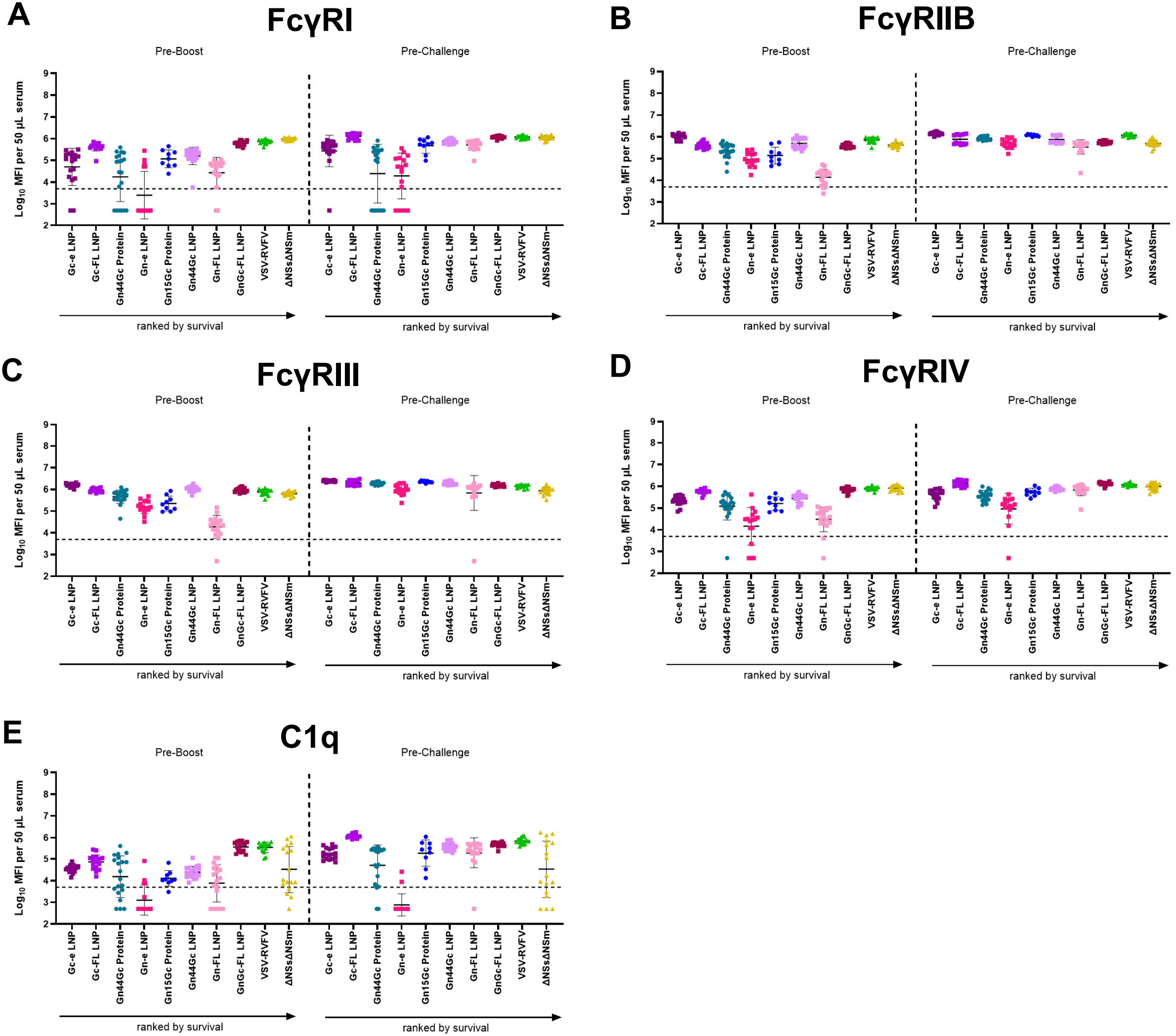
Fc-mediated Responses are Varied. Serum samples from mice were collected pre-vaccine, pre-boost, and pre-challenge and analyzed for Fcγ receptors (FcγRs) and C1q binding. Serum samples were incubated with microspheres coupled to RVFV Gn/Gc or BSA and then incubated with biotinylated Fc receptor proteins pre-bound to streptavidin-PE. The ability of Gn/Gc-specific antibodies to bind (A) FcγRI, (B) FcγRIIB, (C) FcγRIII, (D) FcγRIV, and (E) C1q was determined and graphed in order of survival outcome. BSA and pre-vaccine controls were used to subtract background PE fluorescence as measured by the Bio-Plex 200. The median fluorescent intensity (MFI) of the Gn/Gc beads was multiplied by the corresponding dilution factor for each measurement and log transformed. The limit of detection (LOD) is represented by the dotted line with the LOD equal to 500 for detection of binding to FcγRs. Graphs depict geometric mean. Vaccine groups are arranged on the x-axis based on survival from left to right.

**Supplemental Figure 5:**
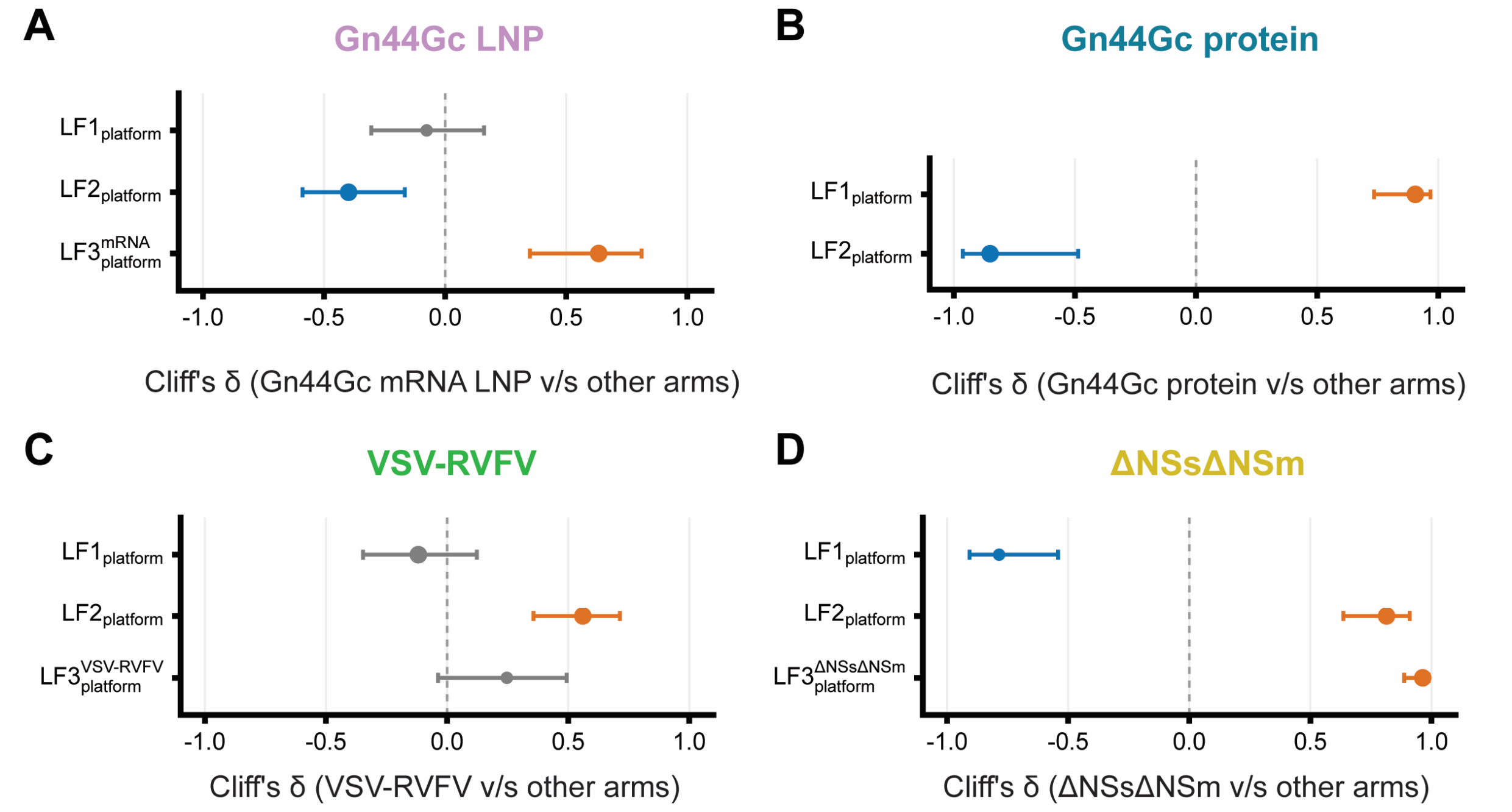
Platform Specific Analyses Supplemental Information. Cliff’s δ of each significant latent factor for the four platform-specific SLIDE models of Figure 6. Each model compares mice that received one vaccine with mice that received any of the other three (n = 69 mice in total): Gn44Gc LNP (A; n = 18 mice), Gn44Gc protein (B; n = 19), VSV-RVFV (C; n = 15) and ΔNSsΔNSm (D; n = 17). Each panel lists the latent factors that were significant for that vaccine’s model. The two factors shared by all four models are named LF1_platform_ and LF2_platform_. A factor significant for only one vaccine is named LF3 with that vaccine as superscript (LF3^mRNA^_platform_, LF3^VSV-RVFV^_platform_, LF3^ΔNSsΔNSm^_platform_). Points are Cliff’s δ with 95% confidence intervals. Positive values (orange) indicate higher factor scores in mice that received the named vaccine. Negative values (blue) indicate higher scores in mice that received the other vaccines. Grey indicates a 95% confidence interval that includes 0. Larger points mark the pair of factors that best separates the vaccine from the rest by cross-validation.

**Supplemental Figure 6:**
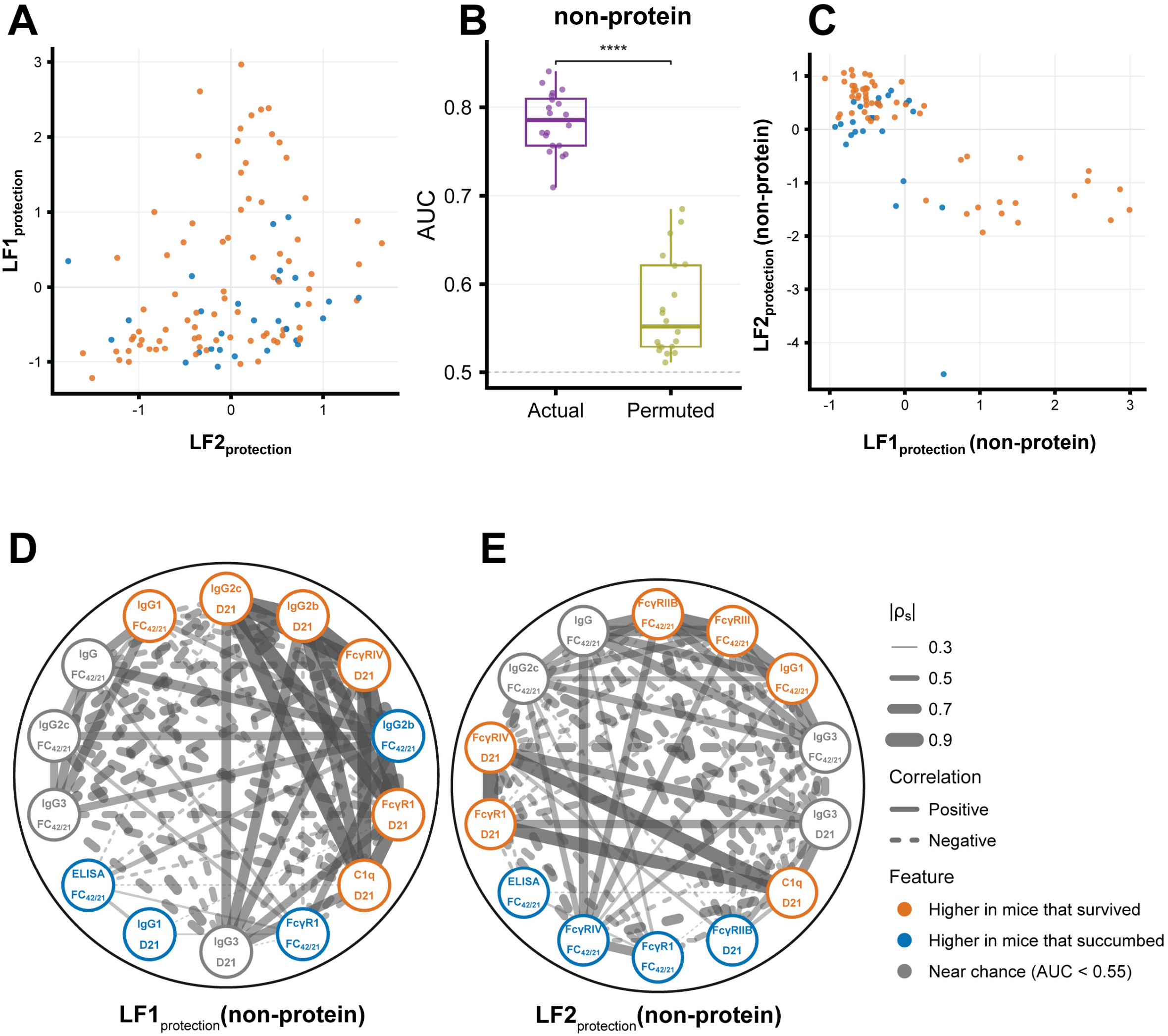
Correlates of Protection Supplemental Information. A) Latent space of the two standalone significant latent factors outlined in Figure 6, LF1_protection_ (y axis) and LF2_protection_ (x axis). Each dot is one mouse, colored by outcome (orange, survived; blue, succumbed). B-D) All panels use the n = 80 challenged mice with complete humoral data (57 survived, 23 succumbed) that remain after the protein adjuvanted vaccine constructs were excluded. SLIDE was fit on the 26 standardized humoral measurements. B) Ten-fold cross-validated AUROC (20 replicates) of the SLIDE model for survival, which included latent-factor interaction terms, compared with a permuted-label control (medians 0.79 and 0.55). Each dot is one cross-validation replicate; the bracket is a Mann–Whitney U test; ****p < 0.0001. C) Latent space of the two significant latent factors, LF1_protection_ (x axis) and LF2_protection_ (y axis). Each dot is one mouse, colored by outcome (orange, survived; blue, succumbed). Correlation networks of D) LF1_protection (no protein)_ and E) LF2_protection (no protein)_. Nodes are the humoral measurements assigned to the factor, with outline color showing the direction of the measurement’s own association with outcome (orange, higher in mice that survived; blue, higher in mice that succumbed; grey, single-measurement AUROC < 0.55). Edges are Spearman correlations across the 80 mice; only pairs with |ρ_s_| ≥ 0.3 and Benjamini–Hochberg-adjusted permutation FDR < 0.05 are drawn. Edge thickness scales with |ρ_s_|; solid lines indicate positive and dashed lines negative correlations.

**Supplemental Figure 7:**
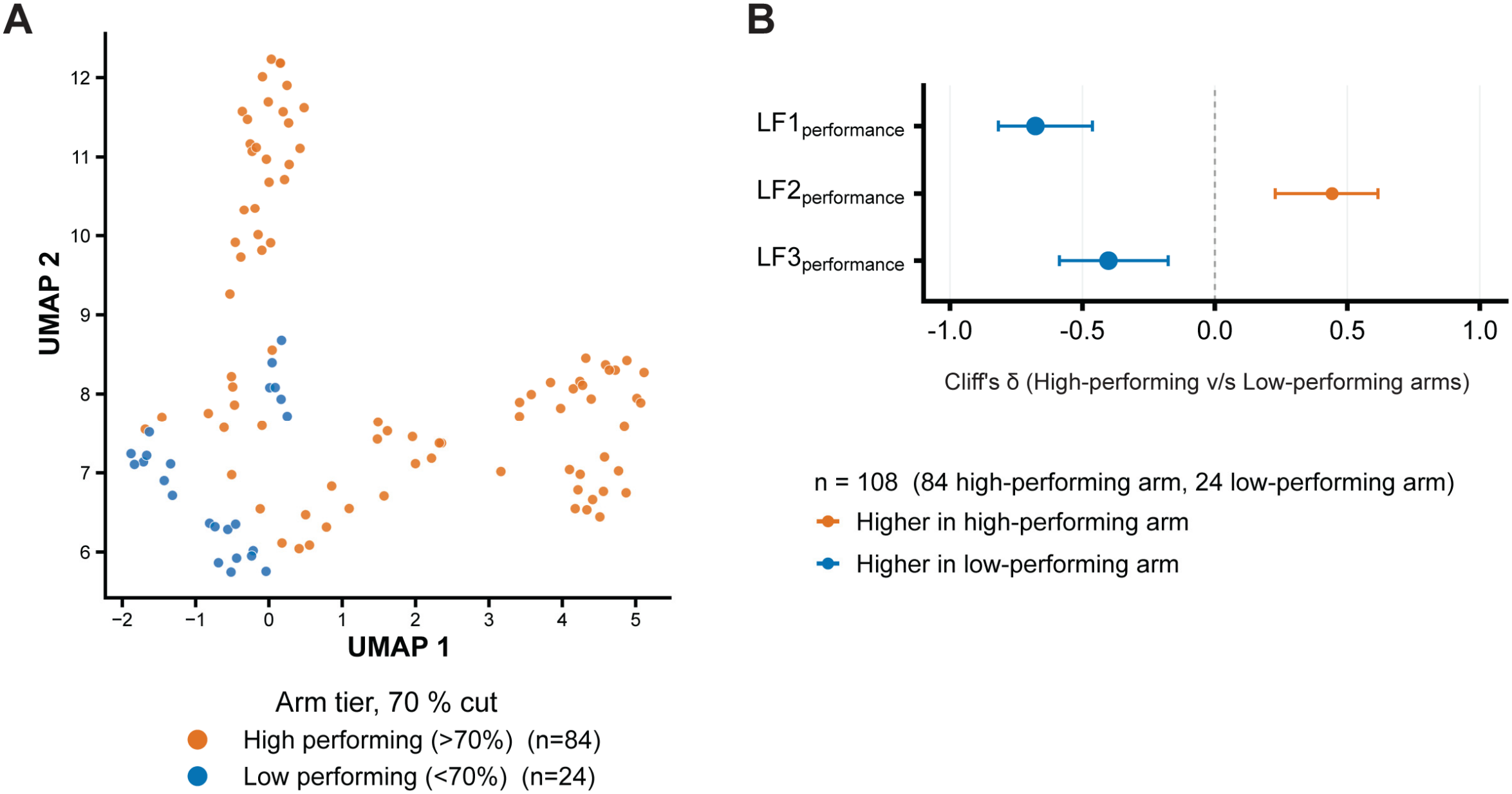
High vs Low Performers Supplemental Information. All panels use the n = 108 challenged mice with complete humoral data, labelled by the performance tier of their vaccine arm (high-performing, > 70% survival, 84 mice; low-performing, < 70% survival, 24 mice; the low tier comprises the two Gc-only constructs, Gc-e and Gc-FL). A) UMAP of the 26 standardized humoral measurements; each dot is one mouse, colored by tier (orange, high-performing; blue, low-performing). B) Cliff’s δ with 95% confidence intervals for each of the three significant latent factors, LF1_performance_, LF2_performance_ and LF3_performance_, comparing high- with low-performing arms. Positive values (orange) indicate higher factor scores in high-performing arms and negative values (blue) higher scores in low-performing arms. LF1_performance_ and LF2_performance_, which have the largest effect sizes, are the pair shown in Figure 6C and D.

**Supplemental Figure 8:**
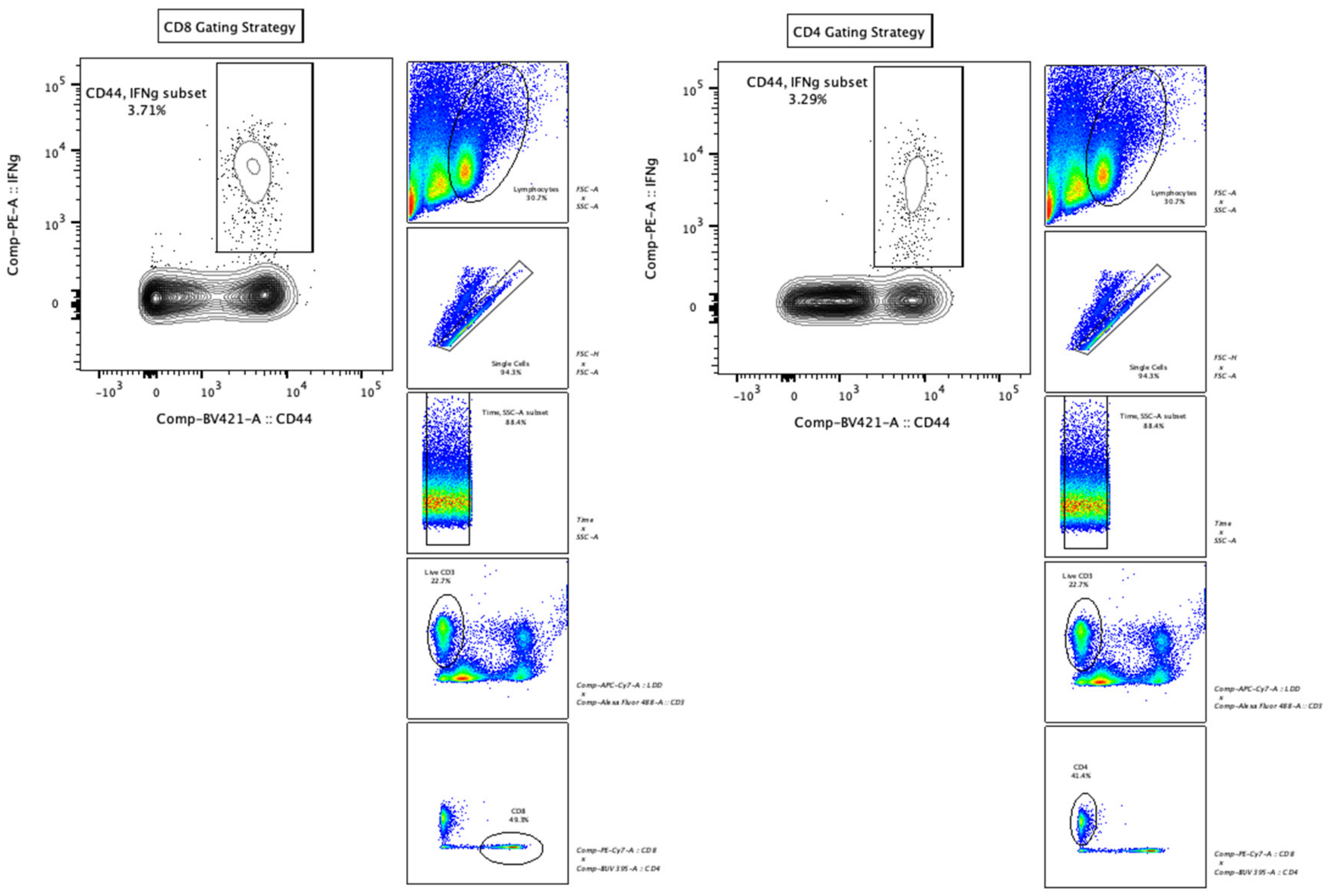
T Cell gating strategy. Events were plotted on a FSC x SSC plot and a lymphocyte gate was placed. FSC x SSC was used to define singlets then a SSC x time gate was used to select homogeneous data. Live T cells were selected by a CD3 x LiveDeadDump (LDD) plot and CD4 or CD8 T cells were selected base upon a CD4 x CD8 plot. The cytokine expressing CD4 or CD8 T cells were defined by placing a gate on the negative stimulation condition and applying it across all samples.

